# Overcoming senescence enables renewable human liver progenitor cells for clonal genome editing and disease modeling

**DOI:** 10.64898/2026.12.22.776100

**Authors:** Kent Li Wong, Yuwen Dong, Anna Maziarka, Haiting Ma

**Affiliations:** Department of Cell and Developmental Biology, School of Molecular and Cellular Biology, University of Illinois Urbana-Champaign, Urbana, IL 61801, USA; Department of Biochemistry, School of Molecular and Cellular Biology, University of Illinois Urbana-Champaign, Urbana, IL 61801, USA

## Abstract

hPSC-derived liver progenitor cells are critical for investigating human liver biology and disease, but are restricted by limited stable renewal and clonal genome editing. We found that telomerase reverse transcriptase (TERT) enables renewable liver progenitor cells (rLPCs) by overcoming p21-associated senescence-like barriers. rLPCs express liver progenitor markers and differentiate into rLPC-hepatocytes and rLPC-cholangiocytes. rLPC-hepatocytes engraft in NRG-*Fah*^−/−^ mice and reduce body weight loss upon nitisinone withdrawal. rLPCs also support efficient CRISPR-mediated genome editing and clonal expansion, enabling knock-in of a miR-122 reporter that reveals dynamic miR-122 activity during differentiation and metabolic perturbations. Furthermore, disrupting the hereditary hemochromatosis (HH) gene *HFE* in rLPCs generates *HFE^−/−^* rLPC-hepatocytes that recapitulate iron overload, which is rescued by restoring *HFE* expression. Analyses of *HFE^−/−^* and HFE-rescued isogenic rLPC-hepatocytes implicate GPX4 reduction and increased susceptibility to ferroptosis in human HH. rLPCs provide a renewable and tractable system to investigate human biology and disease.

**Highlights:**

1. TERT enables renewable hPSC-derived liver progenitor cells (rLPCs)
2. rLPCs expand clonally and retain hepatocyte and cholangiocyte potential
3. Genome editing in rLPCs generates miR-122 reporter to reveal dynamic miR-122 activity
4. *HFE^−/−^* rLPCs model hereditary hemochromatosis and reveal ferroptosis features

## Introduction

During embryonic development, pluripotent cells differentiate to tissue-specific progenitor cells with restricted lineage potential. Tissue-specific progenitor cells constitute important intermediate nodes connecting pluripotent stem cells and terminally differentiated cells. In addition to their essential roles in organogenesis, tissue-specific progenitors and the mechanisms regulating their maintenance and differentiation are important for tissue homeostasis and disease. However, establishing hPSC-derived, tissue-specific progenitor cells with long-term renewal and differentiation capacity remains a major challenge.

One such tissue-specific progenitor is the liver progenitor cell. During mammalian liver development, foregut endoderm cells exposed to fibroblast growth factor (FGF) and bone morphogenetic protein (BMP) signaling express key hepatic transcription factors including HNF4A and commit to the hepatic lineage^1–3^. Known as hepatoblasts, liver progenitor cells are bipotential progenitor cells with proliferative self-renewal capacity and lineage-restricted differentiation potential toward hepatocytes and cholangiocytes^4,5^.

In the adult liver, homeostasis is maintained primarily through the replication of existing hepatocytes and cholangiocytes^6^. Upon injury, both hepatocytes and cholangiocytes can proliferate to restore liver mass and function, providing the liver with a robust regenerative capacity among adult solid organs^6^. Extensive studies indicate that liver regeneration is also mainly driven by proliferation of terminally differentiated cells rather than dedicated stem cells^4,6^. Under conditions in which proliferation of cholangiocytes is impaired, however, hepatocytes transdifferentiate into cholangiocytes^7,8^. Conversely, cholangiocytes can contribute to hepatocytes when hepatocyte proliferation is inhibited during liver injury^9^. These findings suggest lineage plasticity between hepatocytes and cholangiocytes and indicate that progenitor-like states resembling developmental hepatoblasts can emerge in response to liver injury^10,11^.

Additional evidence suggests that subsets of hepatocytes acquire progenitor-like properties during liver regeneration^4^, and proliferating hepatocytes exhibit features of liver progenitor cells^12^. For example, the telomerase reverse transcriptase (*TERT*) is expressed in liver progenitors but is rapidly downregulated upon differentiation^13,14^. TERT-expressing hepatocytes contribute more to liver regeneration during homeostasis and injury than non-telomerase-expressing hepatocytes^15^. Moreover, the *TERT* promoter is activated in hepatocytes during liver regeneration by EGF and HGF signaling^16,17^. Consistent with an important role for TERT in hepatocyte renewal and liver regeneration, approximately 40% of patients with telomere disorders manifest hepatic complications^18,19^. Together, these observations suggest a link between telomerase activity and the proliferative competence of liver progenitor and regenerative cell states.

Human pluripotent stem cells (hPSCs) provide a tractable system for reconstructing human liver development and generating hepatocyte-like cells (hPSC-hepatocytes) through stepwise differentiation that mimics liver development^20,21^. We previously demonstrated that treating hPSC-hepatocytes with Wnt, EGF, and HGF signals that mimic the regenerative liver microenvironment generate hPSC liver progenitor cells (LPCs)^21^. However, these LPCs progressively lose proliferative capacity, limiting their long-term propagation and clonal manipulation. Establishing hPSC-derived LPCs with long-term clonal renewal and differentiation capacity toward hepatocytes and cholangiocytes will contribute to our understanding of human liver biology and disease. However, hPSC-derived LPCs that meet defining liver progenitor criteria, including long-term clonal expansion and bipotential differentiation into hepatocytes and cholangiocytes, remain to be clearly demonstrated. In addition, mechanisms restricting the limited progenitor renewal are poorly understood.

Here, we show that the progressive loss of LPC proliferative capacity is associated with p21 expression and features of senescence. Based on the expression of *TERT* in fetal liver cells^13^ and regenerative hepatocyte populations^15^, we hypothesized that limited TERT expression in LPCs contributes to the reduced replicative potential and long-term renewal of LPCs. Consistent with this hypothesis, we find that TERT expression overcomes p21-associated senescence-like barriers and enables long-term renewal and clonal expansion of hPSC-derived renewable liver progenitor cells (rLPCs) while preserving bipotential differentiation into hepatocytes and cholangiocytes. rLPC-derived hepatocytes engraft in NRG-*Fah*^−/−^ mice and reduce body weight loss following nitisinone withdrawal, supporting their *in vivo* function. rLPCs also enable efficient clonal genome editing. Using the rLPC system, we generated a GFP*^miR-122^* knockin reporter to reveal miR-122 activity dynamics in live cells during rLPC differentiation as well as fatty acid challenge of rLPC-hepatocytes. Furthermore, we model human hereditary hemochromatosis (HH) by editing the disease gene *HFE* using CRISPR-Cas9. *HFE*^−/−^ rLPC-hepatocytes recapitulated key features of HH including iron overload and oxidative stress. Restoring HFE expression rescued the HH-associated pathology. Analyses of *HFE^−/−^* and *HFE*-rescued isogenic rLPC-hepatocytes further implicate GPX4 reduction and ferroptosis in HH. These findings identify a senescence-associated barrier to the stable propagation of hPSC-derived liver progenitors and establish rLPCs as a renewable, clonally editable human liver progenitor system for investigating liver biology and disease.

## Results

### 1. TERT enables hPSC-derived renewable liver progenitor cells (rLPCs)

H1 hPSC-differentiated hepatocytes proliferate in response to liver regeneration–associated signals that activate Wnt-β-catenin and EGFR pathways^21^ (**Fig. 1A**). These cells express liver progenitor markers and are referred to as liver progenitor cells (LPCs). Although these cells could be expanded for multiple passages, enlarged cells began to emerge (**Fig. 1B** and **J**). Furthermore, we could not obtain robust clonal outgrowths after single-cell sorting following CRISPR/Cas9 genome editing experiments in H1 LPCs, suggesting that the proliferative capacity of LPCs becomes restricted during extended culture.

**Figure 1.**
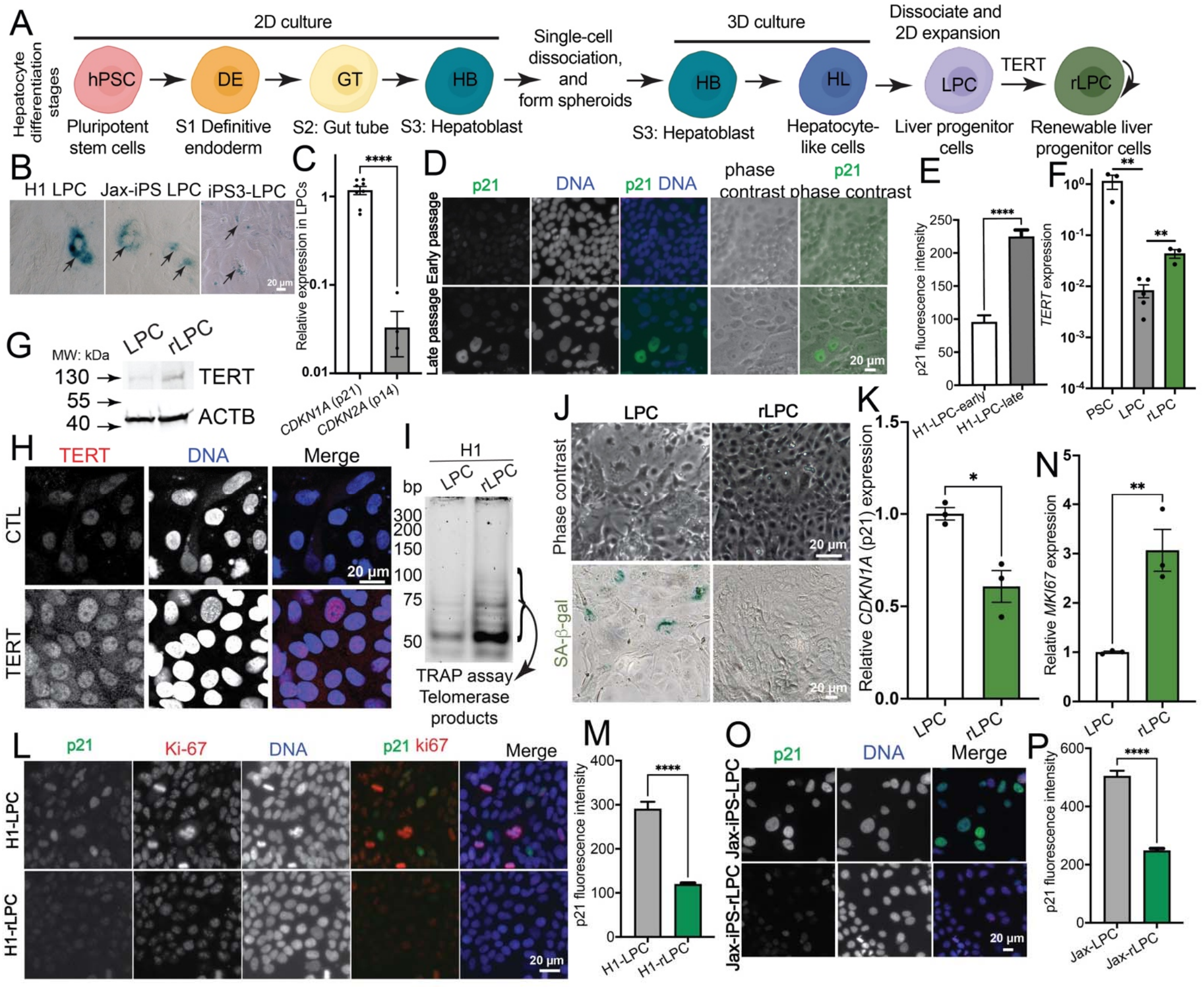
TERT overcomes proliferation limitations of hPSC-derived liver progenitors to establish renewable liver progenitor cells (rLPCs). **(A)** A schematic for generating rLPCs from hPSCs. (B) Representative senescence-associated β-gal (SA-β-gal) staining of LPCs differentiated from H1, Jax-iPS, and iPS3 hPSCs. (C) qPCR analysis of cell cycle inhibitors *CDKN1A* (encoding p21) and *CDKN2A* (specific for p14^ARF^) in H1 LPCs. The *CDKN2A* transcript encoding p16^INK4A^ was not detected and is not shown. (D) Representative immunofluorescence using an anti-p21 antibody on H1-LPC from early and late passages. (E) Quantification of p21 expression (n=49 nuclei for each group). (F) qPCR analysis of *TERT* expression in hPSCs, LPCs and rLPCs. (G) Western blotting for TERT in LPCs and rLPC using ACTB as a loading control. (H) Representative anti-TERT immunofluorescence in LPCs and rLPCs. (I) Telomeric repeat amplification protocol (TRAP) assay showed increased TERT activity in rLPCs compared to LPCs. (J) Representative phase-contrast images (top) and SA-β-gal staining (bottom) of control (CTL) and TERT-expressing hPSC-LPCs. (K) qPCR analysis of *CDKN1A* expression in H1-LPC and H1-rLPCs. (L) Representative immunofluorescence micrographs for p21 and Ki67 in H1 LPC and H1 rLPC. (M) Quantification of p21 immunofluorescence intensity (n=51 nuclei for each group). (N) qPCR analysis of *MKI67* expression in H1-LPC and H1-rLPCs. (O) Representative immunofluorescence staining for p21 in Jax-iPS rLPCs compared to LPCs. (P) Quantifications of p21 immunofluorescence intensity in Jax-iPS LPCs and Jax-iPS rLPCs. Error bars: SEM. *: *p*<0.05, **: *p*<0.01, ****: *p*<0.0001, unpaired two-tailed *t*-tests. Scale bars in B, D, H, J, L, and O: 20 μm.

To determine whether this phenotype was specific to H1-derived LPCs, we generated LPCs from the male KOLF2.1J induced pluripotent stem (iPS) cells (Jax-iPS cells)^22^ and a female iPS cell line iPS3^23^. These hPSC cell lines underwent similar morphological changes during stepwise hepatic differentiation (**Supplemental Fig 1A**). Proper specification of the hepatic lineage was confirmed by expression of stage-specific markers at the hepatoblast (S3) and hepatocyte-like cell (S4) stages by qPCR (**Supplemental Fig. 1B, C**). Similar to H1 LPCs, Jax-iPS LPCs and iPS3-LPCs could be expanded, but enlarged and flattened cells progressively accumulated during passaging (**Supplemental Fig 1D).**

Because the observed cellular morphology can be associated with cellular senescence^24^, we examined additional senescence markers. Cells of long-term passaged LPCs showed increased staining of senescence-associated β-galactosidase (SA-β-gal) (**Fig. 1B, J; Supplemental Fig 1E**), consistent with cellular senescence^24^. Three cell cycle inhibitors, p16^INK4a^, p14^ARF^, and p21, are mediators of cellular senescence^24^. qPCR experiments showed higher expression of *CDKN1A* (encoding p21) than *CDKN2A* (encoding p14^ARF^) (**Fig. 1C**). Another *CDKN2A*-encoded product p16^INK4a^ was undetectable. Furthermore, immunofluorescence confirmed the expression of p21 in large cells of long-term passaged LPCs, whereas p14^ARF^ and p16^INK4a^ expression were barely detectable (**Fig. 1D, E, Supplemental Fig 1F-H**). Together, these findings indicate that prolonged LPC expansion is associated with senescence-like features characterized by increased p21 expression, which could constitute a barrier to long-term expansion^24^.

Telomere dysfunction in cells without sufficient levels of TERT can activate p53-p21 signaling that limits cellular proliferative capacity^24^. We therefore examined whether limited telomerase activity could contribute to the progressive loss of LPC proliferation. *TERT* expression was much lower in LPCs compared with undifferentiated hPSCs (**Fig 1F)**, raising the possibility that limited TERT expression contributes to the restricted expansion of LPCs. To determine whether increasing TERT could overcome the proliferative limitation of LPCs, we transduced H1 LPCs with a TERT expression construct lacking GFP^25^ to maintain compatibility with subsequent GFP-based reporter studies. Increased TERT expression was confirmed by qPCR, immunofluorescence, and western blots (**Fig. 1F-H**). In addition, increased telomerase activity was confirmed by the telomeric repeat amplification protocol (TRAP)^26^ (**Fig. 1I**). TERT-expressing H1 LPCs showed reduced SA-β-gal staining (**Fig. 1J**), decreased *CDKN1A* expression and p21 protein (**Fig. 1K-M**), and increased *MKI67* expression (**Fig. 1N**). These results indicate that TERT expression attenuates senescence-associated features and enables prolonged expansion of H1-derived LPCs.

We next investigated whether TERT expression improves self-renewal of LPCs differentiated from additional hPSC cells. We constructed a TERT-2A-GFP lentiviral vector, and transduced LPCs differentiated from Jax-iPS cells (**Supplemental Fig 2A-D**), and GFP-positive cells were isolated with flow cytometry or mechanical isolation. Increased TERT expression was confirmed by qPCR, immunofluorescence, and immunoblotting (**Supplemental Fig. 2E–G**). TRAP assays confirmed increased telomerase activity in TERT-expressing cells in LPCs (**Supplemental Fig 2H**). Similar to H1-derived cells, TERT-expressing Jax-iPS showed reduced SA-β-gal staining (**Supplemental Fig 2I**), decreased CDKN1A/p21 expression (**Fig. 1O, P**). Similar results were obtained in iPS3-tdT iPS derived LPC and rLPCs (**Supplemental Fig 1I-L**). These findings indicate that TERT expression attenuates senescence-associated features and reduces p21 expression in hPSC-derived LPCs.

Collectively, these findings show that prolonged culture of hPSC-derived LPCs is accompanied by progressive loss of proliferative capacity and acquisition of p21-associated senescence-like features. TERT expression attenuates these features in LPCs differentiated from multiple hPSCs. We hereafter refer to these TERT-expressing, long-term expandable liver progenitor cells as renewable liver progenitor cells (rLPCs) **(Fig. 1A).**

### 2. rLPCs retain liver progenitor marker expression

We next examined whether rLPCs retained expression of liver progenitor markers following TERT expression and expansion. Immunofluorescence demonstrated that nearly all H1-rLPCs expressed the hepatic master transcription factor HNF4A, whereas AFP expression was heterogeneous among cells (**Fig. 2A**). Similar expression levels of HNF4A and AFP were observed in iPS3-rLPCs (**Fig. 2A**), and Jax-iPS rLPCs (**Supplemental Fig 3A**). Consistent with the immunofluorescence results, gene expression analysis using qPCR showed that rLPCs maintained expression of *HNF4A* and *AFP* at levels comparable to or higher than parental LPCs (**Fig. 2B**, **Supplemental Fig 3A-B**).

**Figure 2.**
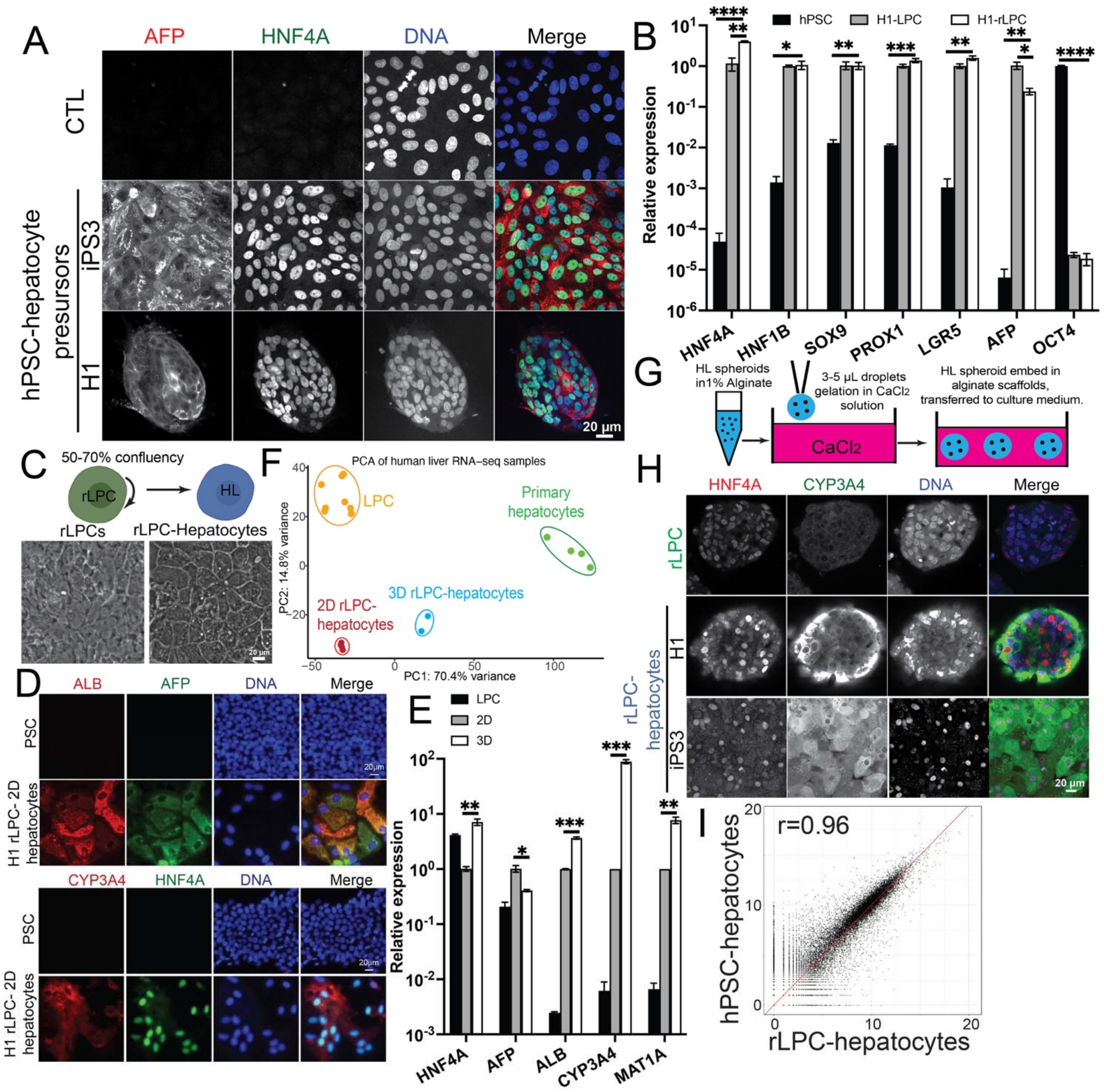
rLPCs express progenitor markers and can differentiate into hepatocytes. (**A**) Immunofluorescence of HNF4A and AFP expression in hPSC-derived liver progenitors differentiated from iPS3 and H1 hPSCs. (**B**) qPCR-based gene expression analysis of markers of liver progenitor and hPSCs in hPSCs, H1-LPCs, and H1-rLPCs. (**C**) Representative phase-contrast images illustrating differentiation of rLPCs into rLPC-hepatocytes using 2D culture. (**D**) Immunofluorescence analysis of AFP and ALB (top) and CYP3A4 and HNF4A (bottom) in hPSCs and H1 rLPC-derived hepatocytes differentiated in 2D culture. (**E**) qPCR analysis of hepatocyte marker gene expression in rLPCs and rLPC-hepatocytes under 2D and 3D differentiation conditions. (**F**) Principal component analysis (PCA) of RNA-seq experiments from LPCs, rLPCs, 2D rLPC-hepatocytes, 3D rLPC-hepatocytes, and primary hepatocytes. (**G**) Schematic of the alginate-based 3D differentiation protocol. H1 rLPCs were embedded in alginate droplets by crosslinking with CaCl₂ and differentiated into hepatocytes using 3D culture. (**H**) Representative immunofluorescence micrographs of rLPCs and 3D rLPC-hepatocytes. Differentiated cells were stained with anti-HNF4A and anti-CYP3A4 antibodies. (**I**) Scatter plot of log2 RNA-seq counts of rLPC-hepatocytes and hPSC-hepatocytes. Pearson correlation, *r*=0.96. Scale bars in A, C, D, and H: 20 µm. Error bars in B and E: SEM; two-tailed Student’s *t*-tests, n = 3 biological replicates. *: *p*<0.05, **: *p*<0.01, ***: *p*<0.001, ****: *p*<0.0001, unpaired two-tailed *t*-tests.

To further characterize the molecular identity of rLPCs, we examined additional liver progenitor markers. H1 rLPCs expressed *HNF1B*, *SOX9*, and *PROX1* at levels comparable to parental LPCs (**Fig. 2B**). These genes have previously been reported as markers of bipotent adult human liver progenitor cells^27^. In addition, the somatic stem cell marker *LGR5*^27^ was also expressed in rLPCs at a level similar to LPCs, and substantially higher than undifferentiated hPSCs (**Fig. 2B**). In contrast, expression of pluripotency gene *OCT4* was dramatically reduced in rLPCs compared to hPSCs (**Fig. 2B**), indicating the proliferative capacity of rLPCs was not associated with a pluripotent state. Similar expression patterns of liver progenitor-associated genes, *LGR5*, and *OCT4* were observed in rLPCs derived from Jax-iPS and iPS3-tdT cells (**Supplemental Fig 3D, E**). Together, these results suggest that rLPCs maintained their liver progenitor identity while remaining distinct from undifferentiated hPSCs.

### 3. Differentiation of rLPCs to hepatocytes *in vitro*

A defining characteristic of liver progenitor cells is their bipotential differentiation capacity toward hepatocytes and cholangiocytes. We first examined the hepatocyte differentiation potential of rLPCs by using a two-dimensional (2D) differentiation system. rLPCs grown on Matrigel-coated plates were switched to hepatocyte differentiation medium lacking the proliferation-promoting factors EGF and Wnt-β-catenin signaling activation (**Fig. 2C**). During differentiation, cells ceased proliferation and acquired distinct cell-cell boundaries and hepatocyte-like morphology (**Fig. 2C**). Immunofluorescence demonstrated induction of the hepatocyte markers ALB and CYP3A4 (**Fig. 2D**). Consistent with the above observations, qPCR demonstrated induction of *ALB*, *CYP3A4*, and the mature hepatocyte-associated gene *MAT1A* (**Fig. 2E**). Together, these results demonstrate that rLPCs retain the capacity to differentiate toward hepatocytes.

To systematically compare the molecular identities of rLPCs and rLPC-differentiated hepatocytes, we performed RNA sequencing of LPCs, rLPCs, and rLPC-hepatocytes. Principal component analyses (PCA) showed that LPCs and rLPCs clustered closely together and were distinct from differentiated hepatocytes (**Fig. 2F**). Transcriptome profile analyses showed that rLPCs showed increased expression of the proliferation marker *MKI67*, and reduced gene expression signatures associated with senescence (downregulation of *GLB1*, and upregulation of *LMNB1*, **Supplemental Fig 3F**). Gene set enrichment analysis (GSEA) also suggested improved proliferation (**Supplemental Fig 3G**). These results indicate that LPCs and rLPCs have similar transcriptional profiles that are distinct from differentiated hepatocytes.

Compared with rLPCs, 2D hepatocyte differentiation was accompanied by coordinated induction of genes associated with hepatocyte identity and function. Hallmark gene set enrichment analysis (GSEA) comparing 2D rLPC-hepatocytes with undifferentiated rLPCs demonstrated enrichment of hepatocyte functional programs including coagulation, complement, bile acid, heme, and xenobiotic metabolism (**Supplemental Fig. 4A**). Hepatocyte genes *ALB*, *CYP3A4*, and *CYP4F2* are among the most upregulated genes in 2D rLPC-hepatocytes compared to rLPC (**Supplemental Fig. 4B**). However, 2D rLPC-hepatocytes remained transcriptionally distinct from primary human hepatocytes in the PCA (**Fig. 2F**), indicating incomplete hepatocyte maturation as commonly observed in hPSC-derived hepatocyte differentiation systems.

To further improve hepatocyte differentiation and maturation, we established a three-dimensional (3D) differentiation system in which dissociated rLPCs formed spheroids, followed by encapsulation within a soft alginate hydrogel (**Fig. 2G**). rLPCs formed consistent spheroids, whereas parental LPCs frequently generate cystic spheroids (**Supplemental Fig. 4C**). Alginate encapsulation maintained discrete spheroid structures during differentiation and reduced spontaneous aggregation between spheroids (**Supplemental Fig. 4D**). Following 3D-differentiation, rLPC-hepatocytes showed expression of hepatocyte markers as shown by qPCR (**Fig. 2E**) and immunofluorescence (**Fig. 2H**). Alginate-embedded 3D differentiation increased expression of hepatocyte marker genes *ALB*, *CYP3A4*, and *HNF4A*, compared with non-embedded spheroid differentiation (**Supplemental Fig. 4E**).

Transcriptomic analysis further demonstrated enhanced hepatic differentiation under 3D conditions. Compared with 2D rLPC-hepatocytes, 3D rLPC-hepatocytes showed enrichment of hepatic metabolic programs, including bile acid metabolism, fatty acid metabolism, xenobiotic metabolism, and coagulation (**Supplemental Fig. 4F**). This was accompanied by coordinated expression of genes involved in xenobiotic metabolism (*CYP3A4, CYP2C9,* and *UGT1A4*), amino acid and nitrogen metabolism (*TAT, ARG1, CPS1,* and *AGXT*), lipid metabolism (*APOE, APOA5,* and *LIPC*), glycogen metabolism (*GBE1*), bile acid metabolism (*BAAT*), and hepatocyte identity and function (*ALB, ASGR1,* and *MAT1A*) (**Supplemental Fig. 4G**). Principal component analysis from RNA-seq experiments showed clear separation of 3D rLPC-hepatocytes from 2D rLPC-hepatocytes, moving closer to primary hepatocytes (**Fig. 2F**). Nevertheless, comparison with primary human hepatocytes identified additional hepatic programs and genes that remained higher in primary hepatocytes (**Supplemental Fig. 4H, I**), indicating substantial but incomplete maturation of 3D rLPC-hepatocytes.

We next asked whether rLPC-derived hepatocytes were transcriptionally comparable to hepatocytes differentiated from hPSCs by comparing their transcriptional profiles. Global gene expression was highly correlated between rLPC-hepatocytes and hPSC-hepatocytes (**Fig. 2I**), demonstrating that hepatocytes generated through the renewable rLPC intermediate acquire a transcriptional state highly similar to that of conventional hPSC-derived hepatocytes. Furthermore, we tested differentiation of Jax-rLPC and iPS3-rLPC, and found that differentiated rLPC-hepatocytes showed similar activation of hepatocyte genes (**Supplemental Fig. 4K-L**). Together, these findings demonstrate that rLPCs provide a renewable progenitor population capable of generating hepatocyte-like cells through both 2D and 3D differentiation, with 3D culture promoting further acquisition of hepatic functional programs.

### 4. rLPC-hepatocytes engraft in vivo and reduce body weight loss in NRG-Fah−/− mice

To assess the *in vivo* function of rLPC-hepatocytes, we transplanted dissociated 3D rLPC-hepatocytes intrasplenically into NRG-*Fah* ^Δexon^^9^/^Δexon^^9^ ^28^ (NRG-*Fah*^−/−^) mice, a model of hereditary tyrosinemia type I in which withdrawal of nitisinone (NTBC) induces liver injury and provides a selective environment for transplanted hepatocytes (**Fig. 3A**). Following NTBC withdrawal, non-transplanted NRG-*Fah^−/−^* control mice progressively lost body weight and reached humane endpoints within approximately two weeks (**Fig 3B**). In contrast, mice receiving rLPC-hepatocytes maintained more stable body weight during the observation period (**Fig. 3B**). Quantification of the body weight curves demonstrated a significantly greater area under the curve (AUC) in transplanted mice compared to controls (**Fig. 3C**), suggesting that transplantation of rLPC-hepatocytes partially attenuated body weight loss in NRG-*Fah^−/−^* mice following NTBC withdrawal.

**Figure 3.**
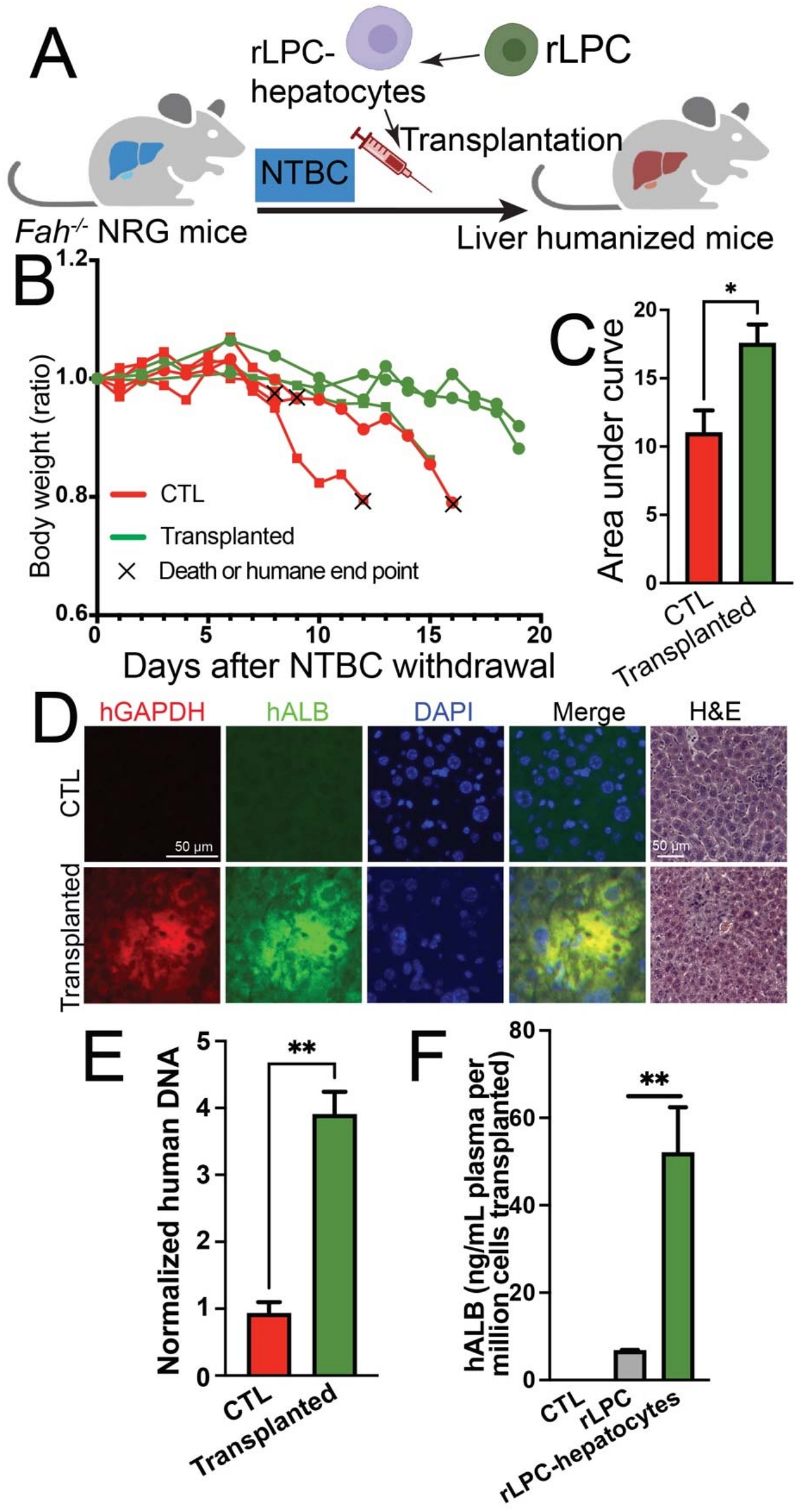
*In vivo* engraftment of hepatocytes differentiated from hPSC-rLPCs. (**A**) A schematic of the transplantation experiments in *Fah*^−/−^ mice. (**B**) Percentage of body weight after NTBC withdrawal in control (n=4) and rLPC-hepatocyte-transplanted NRG-Fah−/− mice (n=3). (**C**) Area under the curve analysis. (**D**) Detection of human hepatocytes in the transplanted mouse liver using anti-human-GAPDH antibody (left panel) and anti-human-ALB antibody (second panel from left). Right panel: H&E (hematoxylin and eosin) staining. (**E**) Detection of human DNA in rLPC-hepatocyte-transplanted mice. (**F**) Human ALB in the plasma of rLPC-hepatocyte-transplanted mice was higher than rLPC transplanted mice. Error bars: SEM. *: *p*<0.05, unpaired two-tailed *t*-tests. Scale bars in D: 50 μm.

To determine whether the transplanted rLPC-hepatocytes engrafted in transplanted mouse liver, we examined liver tissues from transplanted mice. Immunofluorescence using antibodies specific for human GAPDH and human albumin (hALB) further identified human cells within transplant recipient liver tissue (**Fig. 3D**). Human origin of the engrafted cells was confirmed using qPCR analysis with primers specific for human mitochondrial DNA (**Fig. 3E**). Together, these findings demonstrate engraftment of rLPC-derived hepatocytes in NRG-*Fah^−/−^* liver.

We further compared transplantation of undifferentiated rLPCs with differentiated rLPC-hepatocytes. Human albumin was detected in the plasma of recipient mice and was significantly higher following transplantation of rLPC-hepatocytes than undifferentiated rLPCs (**Fig. 3F**). In addition, we did not observe tumor formation from transplanted rLPC or rLPC-hepatocytes within the experimental period. Taken together, these data demonstrate that rLPC-hepatocytes can engraft and persist in the injured mouse liver and provide measurable hepatic function *in vivo*.

### 5. Differentiation of rLPCs to cholangiocytes *in vitro*

To determine whether rLPCs retain bipotential differentiation capacity, we next examined their differentiation toward the cholangiocyte lineage. Retinoic acid (RA) signaling promotes cholangiocyte specification during liver development^29, 30^. Treatment of H1 rLPCs with RA increased expression of the cholangiocyte-associated transcription factor *SOX9* (**Supplemental Fig. 5A**). Because NOTCH signaling is also important for cholangiocyte differentiation^31,32^, we tested immobilized JAG1, a ligand for NOTCH receptors, by coating plates with JAG1-Fc. Combining JAG1-Fc with Matrigel improved cell attachment and increased *SOX9* expression compared with Matrigel alone (**Supplemental Fig. 5B**). Based on these optimization experiments, we established a cholangiocyte differentiation protocol in which rLPCs were cultured on JAG1-Fc-coated plates and treated with FGF10^33^, RA, and activin, followed by forskolin (FSK) and a Rho-kinase inhibitor to further promote cholangiocyte differentiation^33, 34^ (**Fig 4A**).

**Figure 4.**
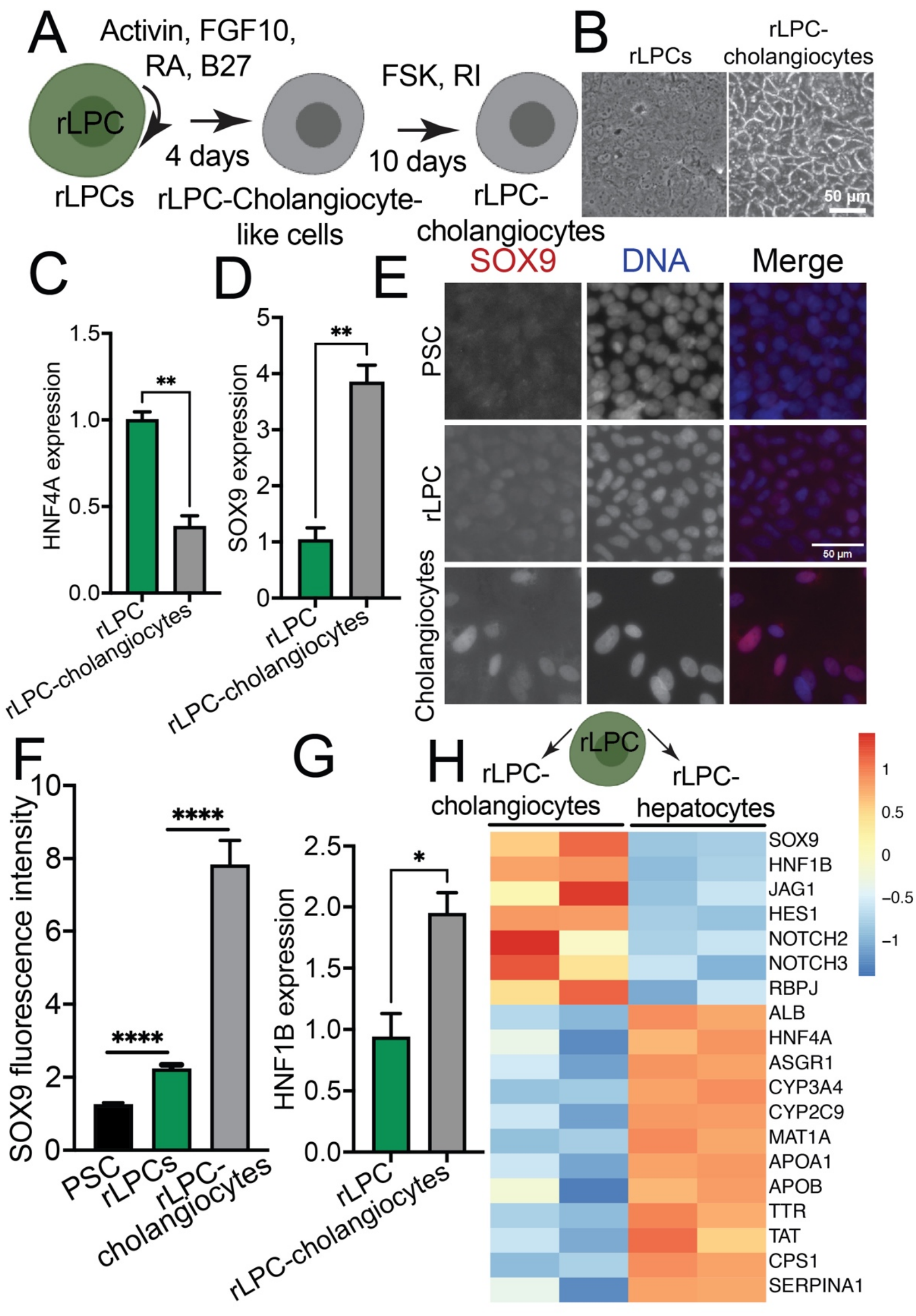
hPSC-rLPCs retain differentiation potential toward cholangiocytes. (**A**) Experimental outline for differentiating cholangiocyte-like cells from rLPCs. (**B**) Representative morphology of rLPC-cholangiocytes. (**C-D**) qPCR analysis of *HNF4A* (C) and *SOX9* (D) in rLPCs and differentiated cholangiocytes. (**E**) Immunofluorescence of SOX9 in PSC, rLPCs, and differentiated cholangiocytes. (**F**) Quantification of SOX9 immunofluorescence intensity. (**G**) qPCR analysis of *HNF1B* in rLPCs and differentiated cholangiocytes. (**H**) Heatmap showing expression of cholangiocyte- and hepatocyte-associated genes in H1-rLPC-derived cholangiocytes and H1-rLPC-derived hepatocytes. Scale bars in B and E: 50 µm. Error bars: SEM. *: *p*<0.05, **: *p*<0.01, ****: *p*<0.0001, unpaired two-tailed *t*-tests, n=3 in C, D, F, and G.

Following cholangiocyte differentiation, H1 rLPC-derived cells acquired an epithelial morphology distinct from that of undifferentiated rLPCs (**Fig. 4B**). Gene expression analyses showed decreased expression of hepatocyte-associated transcription factor *HNF4A* (**Fig. 4C**), and concomitant increases in the expression of cholangiocyte-associated genes *SOX9 (Fig. 4D-F)*, *HNF1B (Fig. 4G)*, and *SLC10A2* (**Supplemental Fig. 5C**).

To further define the molecular identity of rLPC-derived cholangiocytes, we compared their transcriptomes with rLPC-derived hepatocytes. rLPC-cholangiocytes preferentially expressed cholangiocyte/NOTCH-associated genes, including *SOX9, HNF1B, JAG1, HES1*, whereas rLPC-hepatocytes preferentially expressed hepatocyte-associated genes, including *ALB, ASGR1, CYP3A4, MAT1A, APOA1,* and *SERPINA1* (**Fig. 4H**). Hallmark GSEA further demonstrated distinct lineage-associated programs: rLPC-hepatocytes were enriched for oxidative phosphorylation, fatty acid metabolism, xenobiotic metabolism, peroxisomal function, and bile acid metabolism, whereas rLPC-cholangiocytes were enriched for epithelial junction and TGF-β signaling that also promotes cholangiocyte specification (**Supplemental Fig. 5D**).

To test cholangiocyte differentiation in rLPCs of a different genetic background, we differentiated Jax-iPS-derived rLPCs using the same approach. The differentiation decreased *HNF4A* expression and increased *SOX9* and *HNF1B* expression (**Supplemental Fig. 5E**), similar to cholangiocyte differentiation of H1 rLPCs. Together with their hepatocyte differentiation capacity, these results demonstrate that rLPCs retain bipotential differentiation potential toward hepatocyte and cholangiocyte lineages.

### 6. rLPCs enable clonal genome editing and live-cell analysis of dynamics of miR-122 activity

#### 6.1. Clonal genome editing generates *GFP^miR-122^* reporter rLPCs

In addition to the bipotential differentiation, a defining property of renewable liver progenitor cells is their capacity for clonal expansion^4^. We therefore tested whether rLPCs could support CRISPR-mediated knock-in at the *AAVS1* safe-harbor locus^35,36^ and subsequent expansion from individual edited cells. As a functional application relevant to rLPC differentiation, we developed a live-cell reporter for miR-122, a hepatocyte-enriched microRNA that contributes to hepatocyte differentiation, maturation, and metabolic homeostasis^37–39^.

To monitor miR-122 activity in living cells, we generated a destabilized nuclear GFP^40^ (ndGFP) optimized with two *miR-122* binding sites in the 3’ UTR, referred to as the *GFP^miR-122^* reporter (**Supplemental Fig 6A-C**). We targeted *GFP^miR-122^* to the *AAVS1* safe-harbor locus in Huh7 cells by transfecting the *GFP^miR-122^* reporter construct and a plasmid expressing Cas9 and *AAVS1* sgRNA^35,36^. Correct integration was confirmed by junctional PCR and sequencing (**Supplemental Fig. 6D, E**). Experiments in Huh7 *GFP^miR-122^* cells demonstrated an inverse relationship between GFP fluorescence and miR-122 expression, and inhibition of miR-122 increased GFP fluorescence (**Supplemental Fig. 6D, G–H**), validating this *GFP^miR-122^* reporter construct.

We next introduced *GFP^miR-122^* into the *AAVS1* locus of rLPCs using a similar approach (**Fig. 5A**). Following transfection and neomycin selection, individual rLPC clones were isolated and expanded (**Fig. 5B**). Correct genomic integration was confirmed by genotyping PCR (**Fig. 5C**). Inhibition of miR-122 increased GFP fluorescence in *GFP^miR-122^* rLPC (**Supplemental Fig. 6I-J**), confirming that the knock-in reporter remained responsive to endogenous miR-122 activity. These results demonstrate that rLPCs support CRISPR-mediated genome editing followed by clonal expansion from individual edited cells.

**Figure 5.**
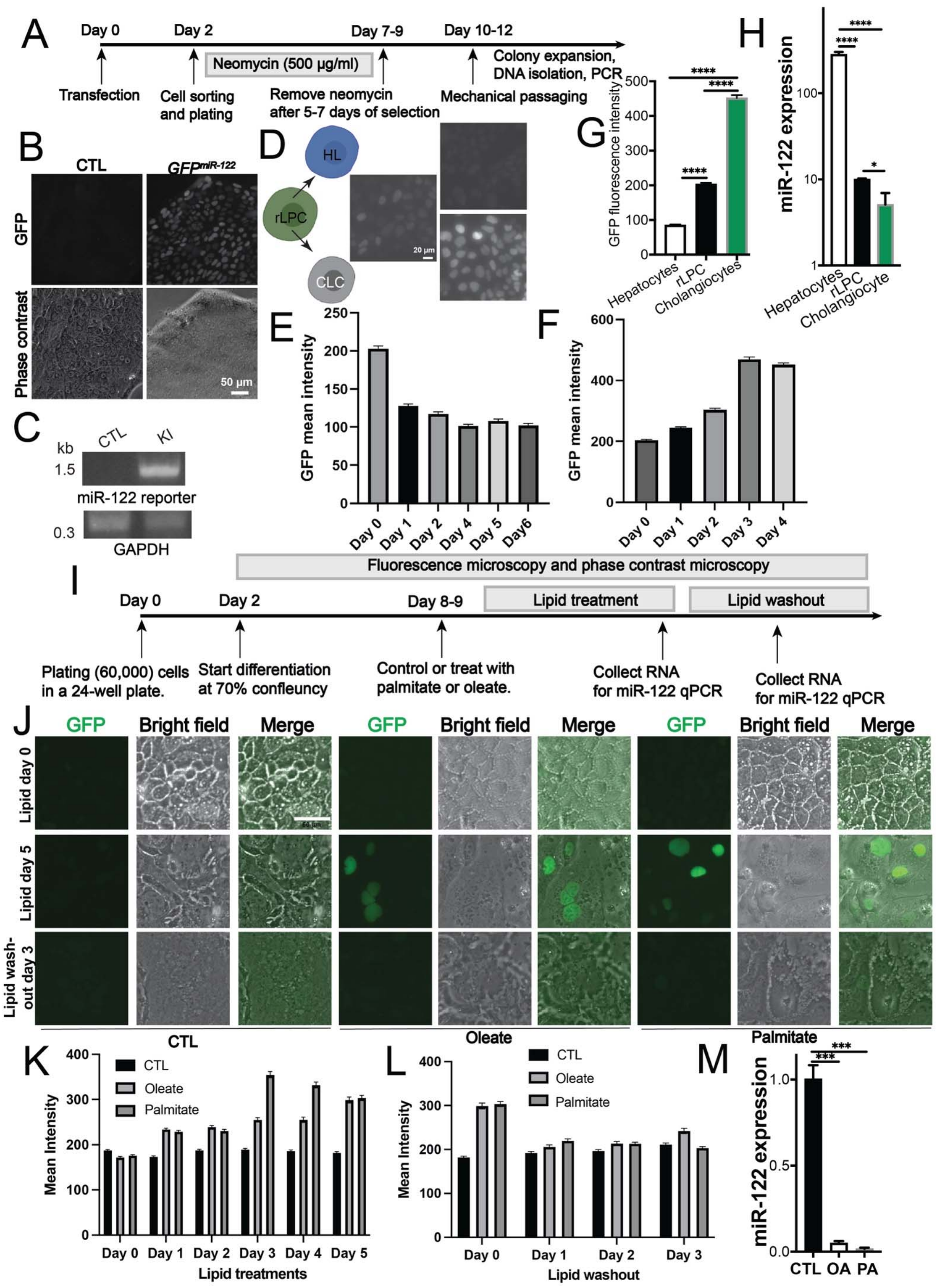
*GFP^miR-122^* knockin reporter rLPCs provide a system to study miR-122 activity in live liver cells during differentiation (hepatocytes vs cholangiocytes) and metabolic challenge by fatty acids. (**A**) Experimental design to generate *GFP^miR-122^* knockin reporter rLPCs. (**B**) Nuclear GFP expression in *GFP^miR-122^* knockin reporter rLPCs. (**C**) Genotyping PCR confirmed knockin allele in *GFP^miR-122^* knockin reporter rLPCs. (**D**) Differentiation of *GFP^miR-122^* knockin reporter rLPCs to rLPC-hepatocytes (top) and rLPC-cholangiocytes (bottom) showed reduced nuclear GFP for rLPC-hepatocytes and increased nuclear GFP for rLPC-cholangiocytes. (**E**) Time course of GFP intensity of rLPC differentiation toward hepatocytes. (**F**) Time course of GFP intensity of rLPC differentiation toward cholangiocytes. (**G**) Quantification of GFP signal in rLPCs, rLPC-hepatocytes, rLPC-cholangiocytes. (**H**) qPCR measurement of miR-122 in rLPCs, rLPC-hepatocytes, rLPC-cholangiocytes. (**I**) Experimental schema to test the effect of fatty acid treatment on *GFP^miR-122^* rLPC-hepatocytes. (**J**) Representative fluorescence micrograph of *GFP^miR-122^* rLPC-hepatocytes treated with oleate or palmitate. (**K**) Quantification of GFP fluorescence intensity during the time course of fatty acid treatment. (**L**) Quantification of GFP fluorescence intensity during the time course of fatty acid washout. (**M**) qPCR measurement of miR-122 in control *GFP^miR-122^* rLPC-hepatocytes and *GFP^miR-122^* rLPC-hepatocytes treated with oleate or palmitate. Scale bars in B and J: 50 µm, in D: 20 µm. Error bars: SEM. *: *p*<0.05, ***: *p*<0.001, ****: *p*<0.0001, unpaired two-tailed *t*-tests.

#### 6.2. *GFP^miR-122^* rLPCs reveal lineage-dependent miR-122 dynamics during rLPC differentiation

We next used the *GFP^miR-122^* rLPCs to monitor dynamic changes in miR-122 activity during rLPC differentiation toward hepatocytes and cholangiocytes. We differentiated the rLPC *GFP^miR-122^* reporter cells toward rLPC-hepatocytes and rLPC-cholangiocytes in 2D, and imaged nuclear GFP expression using fluorescence microscopy. During hepatocyte differentiation, nuclear GFP fluorescence progressively decreased, with a rapid initial decline followed by a slower reduction at later stages (**Fig. 5D, E**). In contrast, cholangiocyte differentiation resulted in progressively increased GFP fluorescence, with a greater increase during later stages of differentiation (**Fig. 5D, F**).

Consistent with the reporter measurements, qPCR analyses showed the lowest miR-122 expression in rLPC-cholangiocytes, highest miR-122 expression in rLPC-hepatocytes, and intermediate miR-122 expression levels in rLPCs (**Fig. 5G, H**). These results are consistent with the established enrichment of miR-122 in hepatocytes^41^. Thus, differentiation of a common rLPC population toward hepatocyte and cholangiocyte lineages is accompanied by opposing dynamics of miR-122 activity, providing a live-cell readout of lineage-associated miR-122 regulation.

#### 6.3. *GFP^miR-122^* rLPC-hepatocytes reveal reversible miR-122 responses to fatty-acid treatment

We next tested whether the reporter could monitor dynamic changes in miR-122 activity in differentiated hepatocytes in response to metabolic challenge. miR-122 is closely linked to liver lipid homeostasis^38^, but its temporal regulation during metabolic challenge and recovery is difficult to assess without a miR-122 reporter. To address this, we treated *GFP^miR-122^* rLPC-hepatocytes with oleate or palmitate and monitored reporter activity longitudinally (**Fig. 5J**). Both fatty acids increased nuclear GFP fluorescence, with palmitate producing a greater response (**Fig. 5J, K**). GFP fluorescence increased progressively during fatty-acid exposure, becoming prominent after approximately 3–4 days (**Fig. 5K**). Consistent with the inverse relationship between GFP fluorescence and miR-122 activity, qPCR confirmed reduced miR-122 expression following fatty-acid treatment (**Fig. 5M**).

To determine whether these changes were reversible, fatty acids were removed after treatment and reporter activity was monitored during recovery. GFP fluorescence progressively decreased following fatty acid withdrawal (Fig. 5J, L), indicating recovery of miR-122 activity. Thus, the *GFP^miR-122^* rLPC-hepatocytes reporter enables longitudinal analysis of reversible changes in miR-122 activity in living rLPC-hepatocytes during metabolic challenge.

Together, these results demonstrate that the *GFP^miR-122^* reporter reveals miR-122 dynamics during hepatocyte and cholangiocyte differentiation and reversible regulation of miR-122 during fatty-acid challenge, establishing renewable rLPCs as a genetically tractable platform for live-cell analysis of dynamic miR-122 activity.

### 7. rLPCs enable isogenic modeling of hereditary hemochromatosis

#### 7.1 Disrupting *HFE* recapitulates HH-associated phenotypes

To determine whether rLPCs can support clonal loss-of-function genome editing for modeling inherited liver disease, we targeted *HFE*, homozygous loss-of-function mutations of which is the predominant cause of type 1 hereditary hemochromatosis (HH). HFE is a transmembrane protein that regulates hepatic iron sensing and the iron homeostatic hormone hepcidin^42,43^. Loss-of-function mutations in *HFE* result in excessive iron accumulation, particularly in the liver, and can cause progressive hepatocellular injury, fibrosis, and ultimate liver failure^42–44^. Although *Hfe* knockout mice showed elevated liver iron levels^45^, mechanisms linking HFE loss and iron overload to human hepatocyte damage remain incompletely understood^42,43, 46^.

We tested whether the hPSC-rLPCs allow homozygous knockout of *HFE* by using a pair of single guide RNAs (sgRNAs) targeting *HFE* exon 3 and exon 4 that encode the N-terminal extracellular domain upstream of the transmembrane domain (**Fig. 6A**). After transfection of HFE-exon3-sgRNA-spCas9-2A-mCherry and HFE-exon4-sgRNA-spCas9-2A-BFP2 plasmids to H1-rLPCs, we sorted mCherry and BFP2 double positive cells with FACS and plated cells at low density (**Supplemental Fig. 7**). After clone outgrowth, mechanical passaging, and genotyping, we identified clones with homozygous mutation in the *HFE* gene, whereas parental controls that did not express HFE-sgRNAs showed wild-type *HFE* sequences (**Fig. 6BC**). Loss of HFE protein was confirmed by western blotting (**Fig. 6D**).

**Figure 6.**
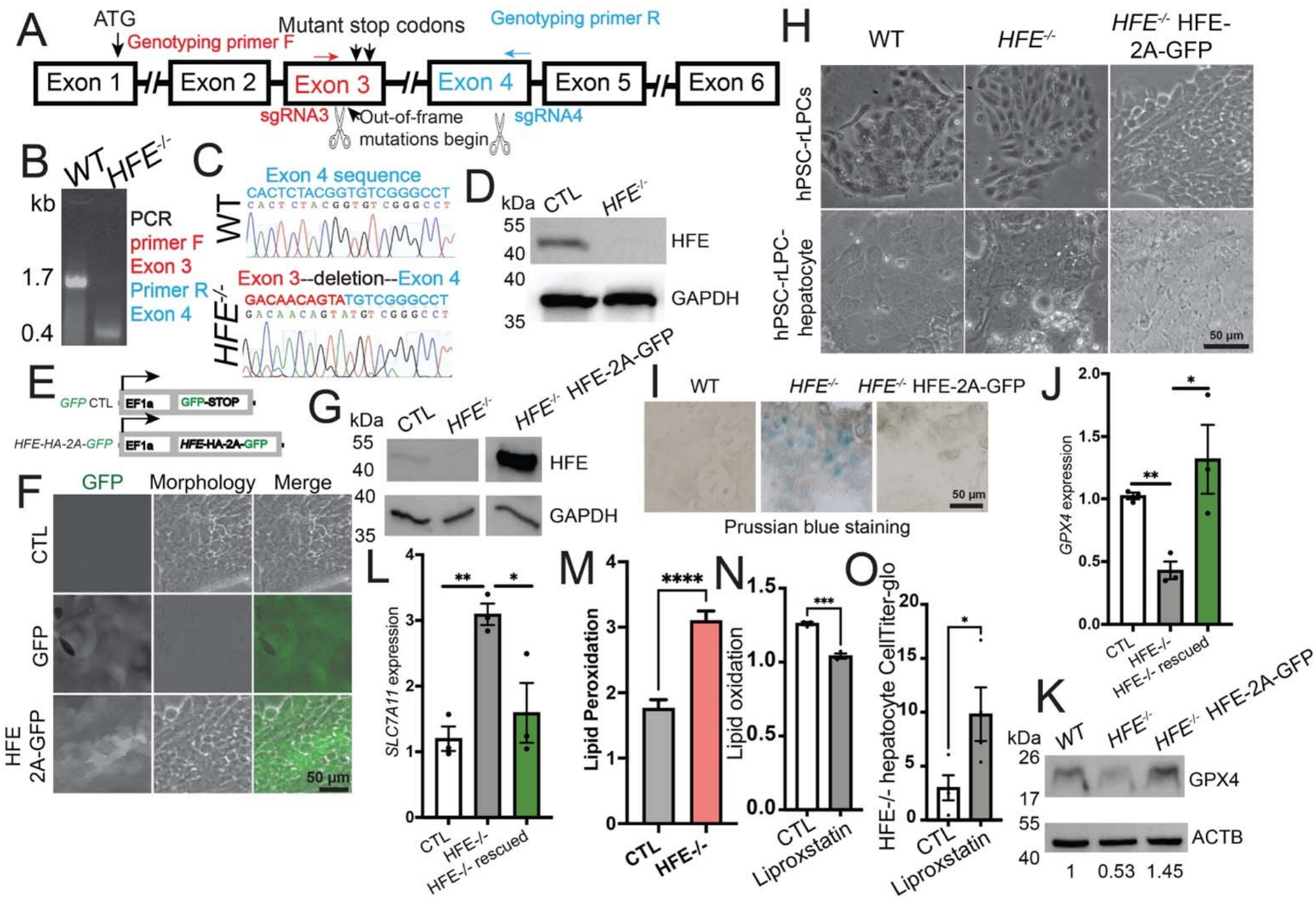
*HFE^−/−^* rLPCs model hereditary hemochromatosis and reveal increased susceptibility to ferroptosis. (**A**) Schematic of the human *HFE* locus showing sgRNAs targeting exon 3 and 4 and genotyping primer locations. (**B**) Genotyping PCR identifying candidate *HFE*^−/−^ rLPC clones. (**C**) Confirmation of *HFE* editing using sequencing. (**D**) Anti-HFE western blotting confirmed loss of HFE protein in *HFE^−/−^* rLPCs. (**E**) Schematic of the HFE-2A-GFP rescue construct and GFP control. (**F**) Generation of *HFE^−/−^* rLPCs stably expressing HFE-2A-GFP or GFP control. (**G**) Western blotting confirmed restoration of HFE protein expression in HFE-2A-GFP rescued *HFE^−/−^* rLPCs. (**H**) Representative phase-contrast images of WT, *HFE*^−/−^, and HFE-rescued *HFE*^−/−^ rLPCs (top) and rLPC-hepatocytes (bottom). (**I**) Prussian blue staining of hepatocytes differentiated from WT, *HFE^−/−^*, and HFE-2A-GFP rescued *HFE^−/−^* rLPCs. (**J**) qPCR measurements of *GPX4* expression in hepatocytes differentiated from WT, *HFE^−/−^*, and HFE-2A-GFP rescued *HFE^−/−^* rLPCs. (**K**) GPX4 protein level measurements by western blotting in hepatocytes differentiated from WT, *HFE^−/−^*, and HFE-2A-GFP rescued *HFE^−/−^* rLPCs. (**L**) qPCR measurements of *SLC7A11* expression in hepatocytes differentiated from WT, *HFE^−/−^*, and HFE-2A-GFP rescued *HFE^−/−^* rLPCs. (**M**) BODIPY 581/591 C11 analysis of lipid oxidation in WT or *HFE*^−/−^ rLPC-hepatocytes. **(N)** BODIPY 581/591 C11 analysis of lipid oxidation in *HFE*^−/−^ rLPC-hepatocytes treated with vehicle or liproxstatin-1 (100 nM). (**O**) Cell viability measured by CellTiter-Glo in hepatocytes differentiated from *HFE^−/−^* rLPCs treated with control or liproxstatin-1. Scale bars in F, H, and I: 50 μm. Error bars: SEM. *: *p*<0.05, ***: *p*<0.001, ****: *p*<0.0001, unpaired two-tailed *t*-tests, n = 3 biological replicates.

The HFE^−/−^ rLPCs retained normal morphology and expansion characteristics similar to wild-type (WT) rLPCs (**Fig. 6H**), and maintained expression of liver progenitor markers (**Supplemental Fig. 8A**), indicating that loss of HFE did not substantially impair liver progenitors. To determine whether *HFE* deficiency affected hepatocyte differentiation, WT and *HFE*^−/−^ rLPCs were differentiated to hepatocytes. *HFE*^−/−^ rLPCs generated hepatocyte-like cells with expression of hepatic markers comparable to control cells (**Supplemental Fig. 8B**), indicating that loss of HFE did not substantially impair hepatocyte differentiation under these conditions.

We next examined whether *HFE^−/−^* rLPC-hepatocytes recapitulated iron-overload phenotype of HH. Prussian Blue staining detected increased ferric iron (Fe^3+^) accumulation in *HFE*^−/−^ hepatocytes compared to WT hepatocytes (**Fig. 6I**). To determine whether this phenotype was caused by the loss of *HFE*, we generated *HFE*^−/−^ rLPCs expressing either HFE-2A-GFP rescue construct or GFP (**Fig. 6E, F**). Restoration of HFE protein was confirmed by western blotting (**Fig. 6G**), and HFE rescued rLPC-hepatocytes showed similar hepatocyte marker expression (**Supplemental Fig. 8B**). Re-expression of HFE reduced Prussian blue staining (**Fig. 6I**), suggesting the iron overload in *HFE*^−/−^ hepatocytes was caused by loss of HFE.

We next performed gene expression analysis of WT and *HFE*^−/−^ hepatocytes. *HFE* transcripts were reduced (**Supplemental Fig 8C**) in *HFE*^−/−^ hepatocytes compared to WT hepatocytes. *HFE*^−/−^ hepatocytes also showed decreased *HAMP* expression^44,47,48^ (**Supplemental Fig 8C**), consistent with disruption of HFE-dependent iron regulation. Together, these findings demonstrate that clonally engineered *HFE*^−/−^ rLPC-hepatocytes recapitulate key cellular and molecular phenotypes of *HFE*-associated HH.

#### 7.2. HFE deficiency increases susceptibility to ferroptosis

We next investigated cellular pathways associated with HFE deficiency by differential gene expression analysis of *HFE*^−/−^ and isogenic HFE-restored rLPC-hepatocytes. Hallmark gene set enrichment analysis revealed enrichment of inflammatory and interferon-response pathways in *HFE*−/− rLPC-hepatocytes (**Supplemental Fig 8D**). In contrast, HFE-rescued rLPC-hepatocytes were enriched for oxidative phosphorylation, fatty acid metabolism, xenobiotic metabolism, and a reactive oxygen species gene set containing *GPX4* and other antioxidant/redox-regulatory genes, suggesting restoration of oxidative-stress defense programs (**Supplemental Fig. 8D**).

Excess Fe^2+^ can promote oxidative damage through the Fenton reaction^43^. We therefore examined oxidative stress in *HFE^−/−^* rLPC-hepatocytes that also showed increased Fe^2+^ by FerroOrange staining (**Supplemental Fig. 8E**). Expression of *SLC7A11*, an oxidative stress-responsive gene involved in cystine uptake and glutathione metabolism^49^, was increased in *HFE*^−/−^ hepatocytes and reduced following restoration of HFE (**Fig. 6L, Supplemental Fig. 8C**), suggesting increased oxidative stress in *HFE*^−/−^ rLPC-hepatocytes.

Because iron accumulation, oxidative stress, and impaired defense against lipid oxidation can increase susceptibility to ferroptosis, we examined GPX4, a major suppressor of ferroptosis^50,51^. *GPX4* expression was reduced in *HFE*−/− rLPC-hepatocytes compared with WT cells and increased following HFE restoration (**Fig. 6J**). Consistently, GPX4 protein abundance was reduced in *HFE*^−/−^ cells and restored by HFE expression (**Fig. 6K**).

We next directly assessed lipid oxidation using BODIPY 581/591 C11. *HFE*−/− rLPC-hepatocytes showed increased lipid oxidation compared with WT cells (**Fig. 6M**). Thus, HFE deficiency was associated with increased intracellular iron, reduced GPX4, and increased lipid oxidation, a combination of features consistent with increased susceptibility to ferroptosis. To test whether ferroptosis contributed functionally to cell death, *HFE*^−/−^ rLPC-hepatocytes were treated with the ferroptosis inhibitor liproxstatin-1^52^. Liproxstatin-1 reduced lipid oxidation (**Fig. 6N**) and partially increased cell viability (**Fig. 6O**), supporting a contribution of ferroptosis to the phenotype. Together, these findings indicate that HFE deficiency increases the susceptibility of human rLPC-derived hepatocytes to ferroptosis and demonstrate the utility of renewable rLPCs for generating isogenic models of inherited liver disease.

## Discussion

Liver progenitor cells are defined by their capacity for self-renewal while retaining the potential to generate both hepatocytes and cholangiocytes. Renewable human liver progenitor cells (rLPCs) are critical for studying human liver biology and disease, but their derivation from human pluripotent stem cells (hPSCs) remains challenging with poorly defined underlying mechanisms. Here, we identified p21-associated senescence-like features as a barrier accompanying the limited long-term expansion of hPSC-derived liver progenitor cells (LPCs). Expression of telomerase reverse transcriptase (TERT) reduced senescence phenotypes and enabled the establishment of renewable liver progenitor cells (rLPCs). rLPCs retained progenitor marker expression and bipotential differentiation toward hepatocytes and cholangiocytes. Leveraging clonal genome editing, we isolated individual rLPC clones carrying distinct genome editing outcomes, providing direct evidence that rLPCs can undergo clonal expansion from individual founder cells following genome engineering. Importantly, clonally expanded rLPCs retained hepatocyte and cholangiocyte differentiation competence. Together, these findings provide complementary functional evidence for two defining properties of liver progenitors: clonogenic renewal and bipotential differentiation. Thus, rLPCs establish a renewable and genetically tractable human liver progenitor system and suggest that overcoming senescence-associated proliferative barriers can enable long-term propagation of lineage-restricted progenitors without affecting their differentiation competence.

Our findings identify p21-associated senescence features as an important constraint on the stable propagation of hPSC-derived LPCs. TERT expression reduced these features and enabled sustained expansion, whereas p14^ARF^ and p16^INK4A^ were not prominently induced under the conditions examined. The mechanism linking TERT to reduced p21 expression remains to be determined. Since *CDKN1A*/p21 deletion was shown to improve liver regeneration^53^, one possibility is that TERT deficiency in hPSC-differentiated LPCs activates the p53-CDKN1A/p21 pathway to compromise self-renewal. It is possible that long-term passaging of LPCs results in telomere attrition that activates p53. Future experiments to generate *TP53*^−/−^ and *CDKN1A*^−/−^ LPCs could be used to further test this possibility.

The requirement for exogenous TERT likely depends on the endogenous telomerase activity of individual hPSC-derived LPC populations. LPCs generated from some hPSC lines may retain sufficient endogenous TERT expression or telomerase activity to support prolonged expansion without exogenous TERT, whereas LPCs with lower telomerase activity may progressively encounter this proliferative barrier. Thus, TERT expression should be viewed as an approach to overcome a limiting proliferative barrier. Importantly, the association between TERT expression and proliferative competence also occurs physiologically within the hepatic lineage. TERT is expressed in a subset of adult hepatocytes with enhanced contributions to liver regeneration^15^. Thus, the ability of TERT to support rLPC propagation is consistent with a physiological relationship between telomerase activity and hepatic cell renewal.

This work extends previous efforts to generate expandable hepatic progenitors from various sources, including hPSCs^54–56^, primary hepatocytes^12,27,57^, and fibroblasts^58^. A distinctive feature of rLPCs is the ability to combine clonal expansion with genome engineering at a lineage-restricted progenitor stage. Individual genetically modified rLPCs can be isolated, substantially expanded as isogenic clones, and subsequently differentiated toward both hepatocyte and cholangiocyte lineages. This separates genome engineering and clonal selection from pluripotency and early hepatic specification, providing a complementary strategy to editing hPSCs when the objective is to investigate gene function in lineage-restricted progenitors or their differentiated progeny. The value of combining hepatocyte expansion and CRISPR-Cas9 genome editing has been demonstrated using primary hepatocytes^12^. rLPCs provide a bipotential, lineage-restricted progenitor intermediate that enables isolation and substantial expansion of individual genome-edited clones before differentiation into genetically defined hepatocyte and cholangiocyte progeny.

The *HFE* knockout model further demonstrates how clonal genome engineering in rLPCs can be used to investigate human liver disease. *HFE*-deficient rLPCs retained progenitor characteristics and hepatocyte differentiation capacity, allowing disease-associated phenotypes to be examined after differentiation rather than during early lineage specification. *HFE*^−/−^ rLPC-hepatocytes accumulated iron and exhibited increased oxidative stress and lipid peroxidation together with reduced GPX4, a major defense against ferroptosis^50^. Importantly, restoration of HFE reversed multiple disease-associated phenotypes, supporting their relationship to *HFE* deficiency. The partial protection by the ferroptosis inhibitor liproxstatin-1 further implicates increased susceptibility to ferroptosis as a potential consequence of HFE deficiency in human hepatocytes. These findings extend the established relationship between iron overload and ferroptosis by linking HFE deficiency directly to ferroptosis-associated phenotypes in a genetically defined human hepatocyte model. The rLPC system therefore provides an experimentally tractable model in which the relationship among iron accumulation, oxidative stress, GPX4 activity, and ferroptosis can be investigated further.

The capacity of rLPCs to generate differentiated cells with *in vivo* function provides an additional measure of preserved lineage competence after expansion. rLPC-hepatocytes persisted in NRG-*Fah*^−/−^ recipient livers, produced human albumin, and were associated with attenuation of body weight loss following NTBC withdrawal. We have not detected tumor formation from rLPC or rLPC-hepatocytes in transplanted mice during the observation period, indicating the cells could be useful for potential translational applications. Results from our transplantation experiment indicate that hepatocyte differentiation before transplantation enhances hepatic function of the transplanted cells *in vivo*, similar to the reported observation that transplantation of differentiated cells outperformed precursor cells in pancreatic beta cell transplantation^35^. Future research using single-cell sequencing and epigenetic profiling to characterize the differentiation of rLPC to hepatocytes and cholangiocytes is expected to provide insights into mechanisms regulating rLPC self-renewal and differentiation. Further improvement of hepatocyte maturation and proliferative competence after transplantation will be necessary to enhance *in vivo* function.

Together, these findings establish rLPCs as a renewable, genetically tractable intermediate between pluripotent stem cells and differentiated liver cells. More broadly, our findings suggest that identifying and overcoming proliferative barriers may provide a strategy for stabilizing otherwise transient hPSC-derived progenitor states while preserving lineage restriction and differentiation competence. Separating genome engineering and clonal expansion from terminal differentiation may enable genetically defined progenitor populations to serve as renewable sources of differentiated cells for studies of human development, disease, and regenerative biology.

### Limitations of the study

Several limitations remain. First, although TERT expression reduced p21-associated senescence-like features and enabled long-term rLPC expansion, the mechanism connecting TERT to this proliferative barrier, including whether telomere dysfunction and p53 activation are involved, remains to be clearly elucidated. Second, rLPC-derived hepatocytes acquire multiple features of differentiated hepatocytes but remain incompletely mature and show limited expansion following transplantation. Third, rLPC-derived cholangiocytes express lineage-associated transcription factors and biliary markers, but their functional maturation and capacity to generate organized biliary structures remain to be tested. A limiting factor is the lack of sufficient understanding of mechanisms regulating maturation of human hepatocytes and cholangiocytes, which the rLPC system could be used to further develop in future research. Addressing these limitations should further define the mechanisms controlling rLPC renewal and improve the functional maturation of their differentiated progeny.

## Acknowledgments.

We thank Dr. W. Qiu’s lab (Loyola University, Chicago) for kindly providing Huh7 cells; members of the H.M. laboratory for discussions; P. Ma, and colleagues of the Department of Cell and Developmental Biology for feedback. We acknowledge Cytometry and Microscopy to Omics Facility (CMtO), the Roy J. Carver Biotechnology Center, the Carl R. Woese Institute for Genomic Biology (IGB) animal facility, and the IGB Biocluster at the University of Illinois Urbana-Champaign for technical and computational support. This work was supported by faculty startup funds from the University of Illinois Urbana-Champaign. A.M. was supported by Jenner Family Summer Undergraduate Research Fellowship and School of MCB Summer Undergraduate Research Award.

## Author contributions

H.M. conceived and supervised the study. H.M. designed most experiments with input from other authors. H.M., K.W., Y.D., and A.M. performed experiments and analyzed data. H.M. wrote the manuscript with input from all authors.

## Materials and methods

### Data and code availability

The raw data of the RNA-seq reported in this study have been deposited to the Gene Expression Omnibus (GEO) database with the accession number GEO: GSE348877 and GSE348879. The software used for data analysis are published and referenced in the methods section. The image-analysis pipeline used for GFPmiR-122 quantification is available at the laboratory GitHub repository (https://github.com/stemepi/cellpose_automation).

### Primary human hepatocytes

Frozen primary human hepatocytes from healthy donors were from BioIvt (Catalog number M00995-P, lot: UES, HKB, SMC, and AQL). After thawing in a 37 °C water bath, the hepatocytes were washed with William’s E medium and lysed in Qiagen RLT buffer with 1% 2-mercaptoethanol. RNA samples were purified with miRNeasy Plus Micro (QIAGEN).

### Culture of human PSCs

Matrigel (Corning 354234) was diluted in cold DMEM/F12 at a final concentration of 80 µg/mL, and 1.25 mL was added to each well of a 6-well plate. Matrigel coating was at room temperature overnight before storage at 4 °C. Matrigel-coated plates were warmed for one hour in a 37°C incubator before plating cells. Human PSCs (H1^59^, KOLF2.1J iPS^22^, and iPS3^23^) were cultured in Matrigel coated 6-well plates in mTeSR Plus medium in a 37°C cell culture incubator with 5% CO_2_. Upon reaching about 70% confluency, cells were washed with 1X PBS without Ca^2+^, and then treated with Versene solutions for about 5 min, and passaged at a 1:4 to 1:6 passage ratio.

### Culture of HEK293T cells

HEK293T cells were maintained in HEK293 medium composed of 435 mL DMEM high glucose, 50 mL heat-inactivated CCS, 5 mL 100x NEAA, 5 mL 100x Glutamine, 5 mL 100x penicillin-streptomycin solution in a 37°C cell culture incubator with 5% CO_2_. Upon reaching 80% confluency, cells were passaged 1:6 with 0.25% trypsin-EDTA.

### Culture of HuH-7 cells

HuH-7 cells were cultured in supplemented DMEM medium composed of 435 mL DMEM high glucose, 50 mL heat-inactivated CCS, 5 mL 100x NEAA, 5 mL 100x Glutamine, 5 mL 100x penicillin-streptomycin solution in a 37°C cell culture incubator with 5% CO_2_. HuH7 cells were maintained between 20-90% confluence. For passaging, cells were washed once with PBS without Ca2+, then treated with 0.25% trypsin-EDTA (1 mL for one well of a 6-well plate) in a 37 °C incubator for about 1-2 minutes. Cells were collected by adding 2-3 mL supplemented DMEM medium, and centrifuged at 200 g for 4 min, followed by 1:3 passage into new cell culture plates.

### NRG-*Fah* mice

All experiments involving laboratory mice were carried out following the guidelines from National Institutes of Health (NIH), American Veterinary Medical Association (AVMA), and UIUC Institutional Animal Care and Use Committee (IACUC). All experimental procedures were approved by IACUC at UIUC.

The NRG-*Fah*+/^Δexon^^9^ (NRG-Fah) mice^28^ were obtained from the Jackson Laboratory (Strain 018454), and housed at an ultra-clean Specific Pathogen-Free (SPF) room with stable temperature (22-24 °C), humidity (40-60%), and 12-hour light-dark cycle. NRG-*Fah*+/− mice were maintained in autoclaved cages with *ad libitum* access to irradiated chow diet (Teklad 2918, a standard 18% Protein Rodent Diet) and autoclaved water. To minimize risk of infection of immune compromised mice, drinking water was prepared by adding 2 mL of 12N HCL for every gallon of water, resulting in a pH of 2.4 to 2.5 verified by a digital pH meter. The water was then autoclaved, cooled and provided for the autoclaved cages.

Nitisinone (NTBC, 2-(2-nitro-4-trifluoro-methylbenzoyl)-1,3-cyclohexanedione) water (8 mg/L) was prepared for the maintenance of NRG-*Fah*^−/−^ mice through the following procedure. To make 1 mg/mL NTBC stock, 200 mg NTBC (Selleckchem S5325) to 200 mL water (Cytiva SH30221.24) with 0.6% NaHCO_3_ (weight/volume) in a bottle covered with aluminum foil. After complete dissolving, the NTBC stock solution was filter sterilized using a 0.22 µm filter (Corning 431118). The filtered solution was aliquoted to 8 mL aliquots and stored in a −20 °C freezer covered with aluminum foil. To make 50% dextrose solution, 550 g dextrose monohydrate was dissolved in water to a final volume of 1L. Then the solution was filter sterilized using a 0.22 µm bottle top filter (Corning 431118). To make 8 mg/L NTBC water, 60 mL 50% dextrose solution, 8 mL 1 mg/mL NTBC stock, and 932 mL autoclaved water were mixed. Mouse water bottles with NTBC water was covered with aluminum foil.

### Cloning

To generate HFE-HA-2A-GFP rescue lenti construct, Addgene plasmid 188766 was digested with MluI and AsiSI and the gel purified larger fragment was used to ligate with the following PCR fragment using HiFi assembly (NEB).

PCR was performed using a synthesized HFE-HA-P2A_GFP_U466AFYKG0-2 plasmid and the following primers HFE_foward caggtgtcgtggaattctcACGCGTccaccATGggcccgcgagccagg, GFP-reverse: gcatgcctgcagggcgatcgcTTActtgtacagctcgtccatgccgtg. Then 1 µL HiFi assembly reaction was used to transform 10 µL NEB stable competent cells. Transformants were inoculated into 5 mL LB medium with 100 µg /mL ampicillin, followed by plasmid miniprep and sequencing verification.

To generate pUIUC-51, pHR-EF1a-TERT-P2A-GFP, Addgene plasmid 188766 was digested with MluI and AsiSI and gel purified larger fragment was used to ligate with the following GFP and TERT fragment using HiFi assembly (NEB).

GFP fragment: PCR product using GFP forward primer ctcagacttcaagaccatcctggactctagaggaagcggagctactaacttc, and GFP-reverse primer gcatgcctgcagggcgatcgcTTActtgtacagctcgtccatgccgtg, with HFE-HA-2A-GFP as the template. TERT fragment: PCR using Addgene 12245 as the template, and TERT-Forward primer: caggtgtcgtggaattctcACGCGTccaccATGccgcgcgctccccgctg, TERT reverse primer: gaagttagtagctccgcttcctctagagtccaggatggtcttgaagtctgag.

HiFi assembly, transformation, and sequence verification were performed as described above.

To generate the *GFP^miR-122^* targeting construct, the coding sequence of GFP-PEST-NLS (Chain B, NUCLEOPLASMIN [Xenopus laevis], nuclear localization signal) (see below) was synthesized at Genscript. Plasmid Addgene 159280^60^ was digested with AgeI and PacI, and ligated to the AgeI, PacI double digested insert, generating plasmid AAVS1-neo-unstable_GFP. AgeI-GFP-PacI, 918 bp. (ATG denotes the start codon) taaccggtCCACCATGGTGAGCAAGGGCGAGGAGCTGTTCACCGGGGTGGTGCCCATCCTGGT CGAGCTGGACGGCGACGTAAACGGCCACAAGTTCAGCGTGTCCGGCGAGGGCGAGGGCGA TGCCACCTACGGCAAGCTGACCCTGAAGTTCATCTGCACCACCGGCAAGCTGCCCGTGCCC TGGCCCACCCTCGTGACCACCCTGACCTACGGCGTGCAGTGCTTCAGCCGCTACCCCGACC ACATGAAGCAGCACGACTTCTTCAAGTCCGCCATGCCCGAAGGCTACGTCCAGGAGCGCAC CATCTTCTTCAAGGACGACGGCAACTACAAGACCCGCGCCGAGGTGAAGTTCGAGGGCGAC ACCCTGGTGAACCGCATCGAGCTGAAGGGCATCGACTTCAAGGAGGACGGCAACATCCTGG GGCACAAGCTGGAGTACAACTACAACAGCCACAACGTCTATATCATGGCCGACAAGCAGAAG AACGGCATCAAGGTGAACTTCAAGATCCGCCACAACATCGAGGACGGCAGCGTGCAGCTCG CCGACCACTACCAGCAGAACACCCCCATCGGCGACGGCCCCGTGCTGCTGCCCGACAACCA CTACCTGAGCACCCAGTCCGCCCTGAGCAAAGACCCCAACGAGAAGCGCGATCACATGGTC CTGCTGGAGTTCGTGACCGCCGCCGGGATCACTCTCGGCATGGACGAGCTGTACAAGAAGC TTAGCCATGGCTTCCCGCCGGAGGTGGAGGAGCAGGATGATGGCACGCTGCCCATGTCTTG TGCCCAGGAGAGCGGGATGGACCGTCACCCTGCAGCCTGTGCTTCTGCTAGGATCAATGTG AAGCGACCTGCCGCCACAAAGAAGGCTGGACAGGCTAAGAAGAAGAAATGATTAATTAAggc

Then plasmid UIUC#11 was digested with PacI and SalI, purify with Zymo DNA purification kit (Zymo D4033), and ligate to annealed oligo 31-32 to generate plasmid UIUC#12 (AAVS1-neo-nuclear-unstable-GFP-miR122).

31:5’ taaCAAACACCATTGTCACACTCCAttaaCAAACACCATTGTCACACTCCAG - 3’

32 5’-3’: tcgaCTGGAGTGTGACAATGGTGTTTGttaaTGGAGTGTGACAATGGTGTTTGttaat

All plasmids were sequenced for verification.

To generate *HFE* sg-exon3, Cas9-2A-cherry plasmid, 5 µg pX330-cherry was treated with 1 µL BbsI-HF (NEB) at 37 °C for 10 h, followed by purification with DNA Clean & Concentrator (Zymo). The following DNA oligos were reconstituted to 100 µM in molecular biology water, and 10 µL annealing reaction was set up using 1 µL NEB buffer 2.1, 5 µL molecular biology water, 2 µL HFE sg1-F, and 2 µL HFE sg1-R, and the annealing program^36^ was run on a thermocycler. Then ligation reactions were set up by mixing 1µL BbsI linearized pX330-cherry (30 ng/µL), 1 µL 1:10 diluted annealed oligo, 3 µL molecular biology H_2_O, 0.5 µL T4 ligase (NEB), 0.5 µL T4 ligase buffer. After incubation overnight at room temperature, 1 µL ligation product was used to transform NEB stable competent cells as described above, followed by plasmid miniprep and sequencing verification.

HFE sg1-F (exon 3) CACCGGCAAGAAGACAACAGTACCG

HFE sg1-R AAACCGGTACTGTTGTCTTCTTGCC

To generate *HFE* sg-exon4, Cas9-2A-BFP2 plasmid, 5 µg pX330-BFP2, and the following oligos were used according to the procedures described above.

HFE sg2-F (exon 4) CACCGCAGTGACCACTCTACGGTGT

HFE sg2-R AAACACACCGTAGAGTGGTCACTGC

### Differentiation of human pluripotent stem cells (PSCs) to hepatocytes-like cells, and rLPCs

The differentiation process was modified based on^21^. Briefly, hPSCs of less than 60% confluency were treated with mTeSR plus medium supplemented with 10 µM Y-27632 for 4-6 hours, then the cells were dissociated into single cells with Accutase (Stem Cell Technology) for about 5 min at 37°C. Then Y-27632-supplemented mTeSR plus medium was added to dissociate cells to single cells by gentle pipetting. After cell counting with a TC20 Cell counter (BioRad), approximately 1.4 million H1, 1.4 million Jax-iPS cells, or 1.2 million iPS3-tdT cells were plated to each well of a 6-well Matrigel-coated plate in mTeSR medium supplemented with 10 µM Y-27632. One day after plating, when cells reached approximately 80-90% confluency, differentiation was initiated by removing mTeSR plus medium, washing cells with DMEM/F12, followed by daily medium changes below:

Day 1 (S1D1): MCDB131 medium with 10 mM Glucose,1.5 g/L NaHCO3, 0.5 % FAF-BSA, 1x Glutamax, 1x Pen/Strep, 100 ng/mL activin, and 3 µM of Chir99021.

Day 2 (S1D2): MCDB131 medium with 10 mM Glucose,1.5 g/L NaHCO3, 0.5 % FAF-BSA, 1x Glutamax, 1x Pen/Strep, 100 ng/mL activin, and 0.3 µM of Chir99021.

Day 3(S1D3): MCDB131 medium with 10 mM Glucose,1.5 g/L NaHCO3, 0.5 % FAF-BSA, 1x Glutamax, 1x Pen/Strep, and 100 ng/mL activin.

Day 4-5 (S2D1-S2D2): Cells were washed once with PBS, then changed to the following stage 2 medium: MCDB131 with 0.5% FAF-BSA, 1.5 g/L NaHCO_3_, 10 mM glucose, 1x penicillin/streptomycin, 1x glutamax, 0.25 mM Vc. For H1 differentiation, 50 ng/mL KGF was used. For differentiation of Jax-iPS cells and iPS3-tdT cells, 10 ng/mL KGF and 10 µM Y-27632 was used.

Day 6-10 (S3D1-S3D5): Stage 3 medium: RPMI-1640 medium with 1x glutamax, 1x NEAA, 1x penicillin/streptomycin, 1x B27 (Invitrogen 17504-044), 50 µg/mL heparin, 0.9% (v/v) of 7.5% NaHCO_3_ stock solution, 10 ng/mL FGF2, and 20 ng/mL BMP4.

Day 11-12 (S3D6-S3D7): After S3D5, 10 µM Y-27632 supplemented S3 medium was added to cells for 6 hours. Then cells were washed with PBS, and dissociated with Accutase for approximately 5 min at 37 °C. Then cells were washed with RPMI-1640 medium with 1% BSA. Approximately 5-6 million cells were plated in 4 ml S3 medium supplemented with 10 μM Y-27632 in each well of 6-well AggreWell 400 plates (Stem Cell Technology, 34425). Next day the clusters were moved to 6-well ultralow adherent culture plates placed on an orbital shaker (placed in a cell culture incubator) set at 90 rounds per minute (rpm) for one more day in S3 medium.

Day 13-26 (S4D1-S4D14): The rest of the differentiation of spheroids was carried out in ultralow attachment plates placed on an orbital shaker (in a cell culture incubator) set at 90 rpm in S4 medium: William’s E medium supplemented with 1x glutamax, HCM SingleQuots Kit (no EGF was added, and 5 µL of insulin was used for 500 mL medium), 1x trace element A, 1x trace element B, 100 nM dexamethasone, 100 nM gamma secretase inhibitor XX, 20 µM forskolin, 1 µM A8301, 20 µM linoleic acid, 20 ng/mL HGF, and 20 ng/mL Oncostatin M.

### Generation of liver progenitors (LPCs)

Stage 4 hPSC-hepatocytes were washed with PBS and dissociated with Accutase as described before^21^. Dissociated cells were plated in the following LPC expansion medium supplemented with 10 µM Y-27632, and plated on Matrigel coated plates.

Liver progenitor cells LPC expansion medium was modified based on the hepatocyte expansion medium^21^. Briefly, William’s E medium with 1x glutamax, HCM SingleQuots Kit without EGF, and reduced insulin (5 µL insulin for 500 mL medium), 1x trace element A, 1x trace element B, 20 µM linoleic acid was mixed 1:1 with Advanced DMEM/F12. Then the following components were added: 1 µM TGFβ inhibitor A8301, 100 nM gamma secretase inhibitor XX, 50 ng/mL EGF, 20 ng/mL HGF, 3 µM CHIR-99021, 5 µM lysophosphatidic acid (LPA), 1 mM N-acetyl cysteine, 2 mM nicotinamide.

After cell attachment, LPC expansion medium with 10 µM Y-27632 was replaced with LPC expansion medium, followed by medium change every two days. Upon reaching confluency, cells were passaged with Accutase and 10 µM Y-27632 was added for the first 5-10 passages during cell plating. Briefly, fresh Matrigel-coated plates were put in a 37°C cell culture incubator one hour before passaging. Medium in cell culture plate was removed, and cells were rinsed once with PBS. After 1 mL Accutase was added to each well of a 6-well plate, the plate was placed in a 37 °C incubator for 5 min. After cell dissociation, 2 mL 0.22 µm filter sterilized PBS with 1% BSA was added to each well. Cells were gently transferred to a 15 mL conical tube for centrifugation at 200 RCF for 4 minutes. The cell pellets were resuspended in LPC expansion medium at a density of 0.15 million cells/mL. Two milliliters were plated each well of a Matrigel-coated 6-well plate to expand the cells. LPC medium was changed every two days, and cells were passaged before reaching confluency.

### Generation of rLPCs

After dissociating a near confluent 6-well plate of LPCs, approximately 10% of the cells were plated in 1 mL LPC expansion medium. One day after plating, TERT-expressing lentiviral stock was 1:200 diluted in LPC expansion medium containing 10 µg/mL polybrene and added to the cells for two days. Then expansion medium was changed every two days, and cells were passaged with Accutase in expansion medium supplemented with 10 µM RI for passage 5-10. Individual rLPCs clones were isolated by sparse plating followed by mechanically passaged under a Nikon SMZ1270 stereo microscope installed in a biosafety cabinet. Passaging of rLPCs was carried out similar to procedures to expand LPCs described above.

### Cryopreservation of LPCs and rLPCs

Cells were dissociated with Accutase, washed with PBS containing 1% BSA, and resuspended in 500 µL rLPC expansion medium and transferred to cryogenic tubes. Then the solution containing 80% FBS and 20% DMSO was added dropwise. Capped tubes were mixed well, and put in a Mr. Frosty freezing container racks (Nalgene 5100-0036) filled with isopropanol and placed in a −80 °C freezer immediately. After overnight storage at −80°C, tubes were transferred to liquid nitrogen for long-term preservation.

### Knockin at the *AAVS1* locus in rLPCs

The approach to generate CRISPR-mediated knockin at the *AAVS1* locus in rLPCs was similar to that previously reported^36^. Approximately 120,000 rLPC cells were plated in each well of Matrigel-coated 12-well plate the day before transfection. Opti-MEM medium was used to set up transfection mixture composed of 1 µg pUIUC#12 (AAVS1-neo-nuclear-unstable-GFP-miR122), 0.4 µg AAVS1-sg-458 constructs and 4.4 µL Lipofectamine 3000, and 1.47 µL P3000 reagent and incubated for 10-15 minutes at room temperature. Then original medium was replaced with 1 mL fresh LPC expansion medium premixed with the transfection mixture.

Two days after transfection, GFP-expressing cells were isolated with fluorescence-activated cell sorting (FACS) using non-transfected cells to establish the GFP-positive gate. Sorted cells were plated at a density of 3000 cells per well of a Matrigel coated 6-well plate. Two days after plating cells, 500 µg/mL G418 was added to the medium for 5 days. After clone expansion, GFP-expressing cells were identified using a fluorescence microscope, and manually passaged using a 20-µL pipette to Matrigel coated 48- or 24-well plate under a Nikon SMZ1270 stereo microscope installed in a biosafety cabinet. After attachment of isolated clones and sufficient growth, cells were expanded into larger culture vessels, then expanded in Matrigel-coated 6-well plate. After another week, clones showing stable nuclear GFP were subjected to genotyping of knockin at the *AAVS1* locus: approximately 100,000 cells were collected in a PCR tube, and lysis in 10-20 µL QuickExtraction buffer (Biosearchtech QE0905T) at 65 °C for 10 min and 98 °C for 5 min. Then 100-200 ng genomic DNA was used for a 20 µL PCR using Q5 high-fidelity 2X master mix, 2 µL 2 µM forward primer (TCTCTCTCCTGAGTCCGGACC), 2 µL 2 µM reverse primer (GAAGAACTCGTCAAGAAGGCGATAGAAGG), and the following PCR program: 98 °C 4 min; 36 cycles of (98 °C 30 sec, 58 °C 30 sec, 72 °C 1min 10 sec); 72 °C for 5 min. PCR products were resolved with 1% agarose gels, followed by gel purification and sequencing with the forward primer. Cells with correctly targeted AAVS1 integration were further expanded.

### Knockout of *HFE* in rLPCs by transfecting Cas9 plasmids using Lipofectamine 3000

One day after plating approximately 120,000 rLPC cells in each well of Matrigel-coated 12 well-plate, Cas9-sgRNA plasmids were transfected using Lipofectamine 3000 with a similar approach described for the knockin experiments using 90 µL opti-MEM, 2.7 µL Lipo3000 reagent, 1.8 µL P3000 reagent, 900 ng plasmid DNA (450 ng human *HFE* sg-exon3, Cas9-2A-mCherry plasmid, 450 ng human *HFE* sg-exon4, Cas9-2A-BFP2 plasmid). Three days after transfection, mCherry- and BFP2-double positive cells were sorted using FACS and plated in Matrigel-coated plates as described above. After colony outgrowth, mechanical passaging was used to isolate different clones using methods described above. Genomic DNA was prepared using QuickExtraction buffer as described above. For genotyping PCR, 100-200 ng genomic DNA was used for a 20 µL PCR using Q5 high-fidelity 2X master mix, 2 µL 2 µM forward primer (HFE genotyping forward primer, CACAACCACAGCAAGGGTATGTGG), 2 µL 2 µM *HFE* genotyping reverse primer (CTTTAGGTTCGAACTCCTTGGCATCC), and the following PCR program: 98 °C 4 min; 38 cycles of (98 °C 30 sec, 60 °C 30 sec, 72 °C 1min 10 sec); 72 °C for 5 min. PCR products were resolved with 1% agarose gels, followed by gel purification and sequencing with the forward primer.

### Transfection of miR-122 inhibitors in *GFP^miR-122^* rLPCs

LNA miR-122 microRNA inhibitor and negative control oligos were reconstituted with sterile TE buffer to 50 µM. For each well of a 24-well plate with approximately 30% confluent rLPCs, 1.5 µL Lipofectamine 3000 was diluted in 50 µL Opti-MEM. miRNA inhibitors were diluted 1:200 from a 50 µM stock, and 7.8 µL of the diluted inhibitor was used per well. The Lipofectamine and inhibitor solutions were mixed and incubated for approximately 15 min before addition to cells.

### Differentiation of rLPCs into hepatocyte-like cells in 2D culture

rLPCs were passaged from a near confluent 6-well plate well to three wells of Matrigel-coated 6-well plate wells. When cells reach 60-70% confluency, cells were washed once with PBS, and changed to the following hepatocyte differentiation medium: William’s E medium supplemented with 1x glutamax, HCM SingleQuots Kit (no EGF was added, and 5 µL of insulin was used for 500 mL medium), trace element A (500 µL), trace element B (500 µl), 100 nM dexamethasone, 100 nM gamma secretase inhibitor XX, 20 µM forskolin, 1 µM A8301, 20 µM linoleic acid, 20 ng/mL HGF, and 1 mM N-acetylcysteine. Medium was changed every two days for one week, followed by the same medium with 1 µM T3 for one week with medium change every other day. For 96-well plates, 10,000 cells in 100 µL were typically plated per well; for 48 well plates, 15,000 to 30,000 cells per well, for 24 well plates, 60,000 to 90,000 cells per well were used.

### Differentiation rLPCs to hepatocyte-like cells in 3D culture

Formation of 3D spheroids from rLPCs was based on an approach modified from^21^. Briefly, for H1 rLPCs and iPS3 rLPCs, cells from a newly confluent 6-well plate were dissociated with Accutase and washed in PBS with 1% BSA as described above. Cells from one to two 6-well plate wells were resuspended in 4 mL of hepatocyte differentiation medium without T3, and plated in one well of a low attachment plate placed on an orbital shaker (placed in a cell culture incubator) set at 90 rpm. The next day, formed spheroids were transferred to a new well in 4 mL of the same differentiation medium for one week with medium change every two days. Then hepatocyte differentiation medium with 1 µM T3 was added for another one to two weeks with medium change every other day.

For Jax-iPS LPCs and Jax-iPS rLPCs, cells were prepared the same way, and a total of 4-5 million cells were plated in 4 mL of hepatocyte differentiation medium without T3 and plated in one well of a 6-well AggreWell 400 plate. After overnight incubation in a cell culture incubator, the spheroids formed and were collected by gentle dislodging with a 1 mL pipette, and transferred to a well of a 6-well low attachment plate followed by 3D culture as described above.

For alginate embedding, sodium alginate solution (1% in 0.9% NaCl) was filter-sterilized through a 0.22 µm syringe filter. Formed spheroids were moved to a 1.5 mL tube, washed once with PBS without Ca^2+^. Then 1% alginate solution was added to resuspend the spheroids, and added dropwise to 3 mL of sterile 20 mM CaCl_2_ in 0.9% NaCl solution placed in a new well of low attachment plates. Alginate encapsulated spheroids formed in the CaCl_2_ solution were cultured in the hepatocyte differentiation medium as described above.

To isolate alginate-embedded spheroids, alginate-embedded spheroids were transferred to a 1.5 mL Eppendorf tube, and the medium was removed. Approximately 100 µl of the 55 mM sodium citrate buffer in 0.9% NaCl (pH7.0) was added. After 1-2 min in the citrate buffer, the embedded spheroids are dissociated from the gel and settled to the bottom of the tube, add 1 mL of 1% BSA to dilute and let the cells sink to the bottom. Collect samples by centrifugation and wash once with PBS with 1% BSA.

To dissociate released 3D spheroids to single cells, wash once with PBS, and add 400 µL Accutase, and put on the shaker in a cell culture incubator with mixing every 10 minutes until most spheroids are dissociated into individual cells. Then PBS with 1% BSA was used to wash the samples, followed by centrifugation. Cells were resuspended in DMEM/F12 medium for transplantation.

To isolate RNA from the samples, resuspend the pellets in 100 µL alginate lyase (20 U/mL in PBS), and incubate for 10 min at 37°C, with gentle mixing during incubation. Wash once with PBS as described before. The washed spheroids were lysed in Qiagen RLT buffer with 1% 2-mercaptoethanol. Pipetting up and down, vortex, and grind with an RNase-free pestle before freezing in a −80 °C freezer. After thawing, RNA purification was performed using miRNeasy mini or micro kits, and using RRT buffer in the process.

### Differentiation rLPCs into cholangiocyte-like cells

Coat 12-well plate with 10 µg/mL goat-anti-human IgG Fc (Jackson 109-001-008) overnight at 4 °C. Then, after PBS wash once, coat with 10 µg/mL JAG1-Fc-tagged (R&D 1277-JG) overnight at 4 °C. Then remove the solution and coat with Matrigel as described before. Approximately 0.2 million rLPCs were plated to each well of the coated 12-well plate in LPC medium. When cells reached confluent, start differentiation by washing with PBS and replacing. the medium with cholangiocyte specification medium (RPMI-1640, 1x glutamax, 1x B27, 50 ng/mL activin, 50 ng/mL FGF10, 1 µM RA) with daily medium change for 4 days. Then, the medium was changed to cholangiocyte maturation medium^33^ (DMEM/F12, 0.1% BSA, 1x B27, 50 µg/mL ascorbic acid, 5 µM Y-27632, 5 µM forskolin). The medium was changed every other day for a total of 10 days.

### Lentiviral packaging

Approximately 60%-70% confluent HEK293T cell cultures were transfected with 5 µg pMD2.G, 10 µg psPAX2, and 10 µg transfer plasmid were mixed with 1 mL Opti-MEM medium. Then 75 µL Lipofectamine 2000 was diluted in 1 mL Opti-MEM medium and mixed with the diluted plasmid and put at room temperature for 10 min. Then the old medium was replaced with 10 mL HEK293 medium mixed with the transfection mixture. One day after transfection, the medium was changed to 12 mL HEK293 medium. The conditioned medium was collected every day for 3 days, pooled, filtered through a 0.45 µm syringe filter, and ultracentrifuged in Beckman Thinwall Ultra-Clear tubes using a Thermo Sorvall wX+ centrifuge at 29700 rpm for 2 hours at 4 °C. Then the pellets were resuspended in 300-500 µL PBS overnight at 4 °C before aliquoting and storage at a −80°C.

### Generating stable knockin in HuH-7 cells, miR-122 inhibitor transfection, and RT-qPCR

To generate HuH-7 *GFP^miR-122^* reporter cells, approximately 0.2 million HuH-7 cells were plated in one well of a 6-well plate. The next day the cells were transfected with 10.5 µL Lipofectamine 2000 using 2.5 µg pUIUC#12 (AAVS1-neo-nuclear-unstable-GFP-miR122), and 1 µg AAVS1-sg-458 constructs, and Opti-MEM. One day after transfection, cells were selected with supplemented medium with 500 µg/mL G418 for 12 days, followed by recovery in supplemented medium without G418. Clusters of cells with nuclear GFP were manually passaged to 24-well plates under a Nikon SMZ1270 stereo microscope installed in a biosafety cabinet, and expanded.

Genotyping of knock-in at the *AAVS1* locus was performed using approximately 100,000 HuH-7 cells with the same procedure described before.

Transfection of Qiagen miRNA inhibitor was performed using a similar approach described above.

miR-122 RT-qPCR. Cells were lysed in Qiagen RLT buffer with 1% 2-mercaptoethanol. RNA samples were purified using miRNeasy Tissue/Cells Advanced Mini Kit. Qiagen miRCURY LNA RT kit was used for reverse transcription reactions of microRNAs, followed by qPCR using Qiagen hsa-miR-122-5p miRCURY LNA miRNA PCR Assay with 5S rRNA as an internal control. qPCR reactions were run on a StepOne real-time PCR system using SYBR chemistry followed by ΔΔCt analysis. Experimental procedures were performed based on manufacturers’ instructions.

### NRG-*Fah* mice breeding and genotyping

NRG-*Fah*^+/−^ mice 6 weeks 4 months of age were set up to breed to produce homozygous NRG-Fah^−/−^ mice. Pregnant female mice were separated in autoclaved cages with 8 mg/L NTBC water described above through the pregnancy and nursing period until pups were genotyped as described below.

*Fah*+/^Δexon^^9^ genotyping procedure: 3-4 days before weaning, a small piece of tissue from the tail or the ear was collected with a pair of surgical scissors from pups from NRG-*Fah*+/− breeding pairs. Any bleeding wound was treated by applying styptic powder. The collected tissue was put in 15 µL QuickExtract DNA Extraction solution (Biosearch Technology QE09050) in PCR tubes. The samples were heated at 65 °C for 40 min followed by 98 °C for 5 min on a thermocycler, resulting in DNA concentration approximately 1-2 µg/µL. A genotyping protocol was set up as the following: 10 µL 2x Q5 mixture (NEB M0492); 2 µL 2 µM forward *Fah* genotyping primer AGGTCAAGGACAGGAAGCAG); 2 µL 2 µM reverse *Fah* genotyping primer (GTTTTCAGCAGAAGGGTGCT); 500 ng genomic DNA; molecular biology grade water was added to a final volume of 20 µL. After running the following PCR program: 98 °C 4 min; 10 cycles of touch down (98 °C 30 sec, 65°C (reduce 0.5 °C each cycle for 10 cycles) 30 sec, 72 °C: 20 sec); 32 cycles (98 °C 30 sec, 60°C: 30 sec, 72 °C: 20 sec), 72 °C: 5 min. The PCR products were resolved on a 2% TAE agarose gel run at 100 V for 40-50 min. Genotype assignment were based on: 138 bp band only: *Fah*^−/−^; 228 bp band only: *Fah*^+/+^, both 138 bp and 228 bp bands: *Fah*^+/−^. Identified *Fah*^−/−^ mice were provided with 8 mg/L NTBC water until experimentation. *Fah*^+/+^ and *Fah*^+/−^ mice were weaned to autoclaved cages with autoclaved water.

### Intrasplenic transplantation in *Fah^−/−^* mice

NRG-*Fah^−/−^* mice aged between 8 to 12 weeks were used for splenic transplantation of rLPCs or rLPC-hepatocytes. One day before transplantation, *Fah*^−/−^ NRG mice were weighed and NTBC water was replaced by regular autoclaved water. During transplantation day, *Fah*^−/−^ NRG mice were administered 10 mg/kg dexamethasone dissolved in 3% DMSO, 45% PEG-300, and 52% saline by intraperitoneal injection 5 min before transplantation^61^. Intraperitoneal injection of avertin/tribromoethanol (500 mg/kg body weight) was used for anesthesia. Fresh avertin stock was made by mixing 0.9 mL t-amyl alcohol and 1.5 g tribromoethanol in a glass bottle, and avertin was dissolved by gentle rotation at 37 °C. To make avertin working solution, 60 µL 1.667 g/mL avertin stock was added to 5 mL 0.9% NaCl solution.

After anesthesia, fur on the left side of the body was removed with a hair clipper. After eye lubrication was applied, skin with hair removed was prepared with betadine and 70% ethanol scrubbing. An incision was then made through the skin and abdominal wall of the left flank using sterile surgical scissors. The spleen was exteriorized and stabilized gently with autoclaved and sterile saline-moistened cotton applicators. A 1-mL syringe with a 27-gauge (27-G) needle was used to inject one million rLPCs or rLPC-hepatocytes in approximately 50 µL DMEM/F12 medium. The spleen was returned to the peritoneum, and absorbable suture was used to close the body wall and the outer wound was closed with wound clips. Transplanted mice were administered 10 mg/kg dexamethasone dissolved in 3% DMSO, 45% PEG-300, and 52% saline via intraperitoneal injection every day for two days after surgery^61^. NTBC water was provided 2 days after surgery for 3 days. Then NTBC water was removed and daily weight was monitored. Humane endpoints were set when mice lose 20% of initial body weight.

### Challenge Fah^−/−^ NRG mice with NTBC water removal

Control or transplanted NRG*-Fah*^−/−^ mice were weighed before replacing NTBC water with autoclaved water. Mouse body conditions were monitored every day, and body weight were recorded. When mice became moribund or reaching humane end point (losing 20% or more of initial body weight), liver samples were collected after euthanasia followed by histology analysis below.

### Immunofluorescence of mouse tissue

Dissected liver tissues were fixed in 10% neutral-buffered formalin (Sigma HT501128) overnight at 4 °C with gentle shaking. Then formalin solution was changed to PBS, and tissues were processed by paraffin infiltration and embedding. 5-µm sections were obtained with a Leica RM2255 rotary microtome. Tissue sections were spread on a water bath and picked up with Superfrost Plus microscope slides (Fisher Scientific 1255015). The slides were dried by baking at 59 °C for 2 hours using an oven. Then slides were deparaffinized and rehydrated with the following steps: xylene: 5 min x3 times; 100% ethanol, 3 min x twice, 95% ethanol for 3 min, 70% ethanol for once, and wash with running tap water for 2 min. Antigen retrieval was performed by heating in citrate buffer (10mM Sodium Citrate, 0.05% Tween 20, pH 6.0) for 5 min using a pressure cooker.

Antigen-retrieved sections were blocked with 1% BSA in PBS with 0.1% Tween-20 at room temperature for 30-60 min. Then primary antibodies were diluted in PBST with 1% BSA (Rabbit anti-human GAPDH antibody (EPR6256) AB128915, 1:500, Goat anti-Human Albumin antibody, Bethyl A80-229A, 1:100), and incubated with the tissue slices overnight. After 4×5 min wash with PBST, Alexa Fluor-conjugated secondary antibodies were diluted in blocking buffer and incubated for 30-60 min at room temperature. After 4×5 min wash with PBST washing, 40-50 nM Sytox green (Thermo Fisher S7020) was used to stain the nuclei for 10 min. After 2x 5 min wash, VECTASHIELD Antifade Mounting Medium (Vector labs H-1000-10) was used to seal the slides with a # 1.5 cover slide. Images were acquired using a Zeiss LSM 900 confocal microscopy and analyzed using ImageJ.

### Senescence beta galactosidase staining

Senescence beta galactosidase staining was performed using a Senescence beta galactosida staining kit (Cell Signaling Technology) based on manufacturer’s instruction. Bright field images were acquired with a Nikon DS-Fi1 color camera attached to a Nikon Ti inverted microscope.

### Western blot

Cells from a 6-well plate were washed with PBS once, then lysed in 200 µl NP40 buffer (10 mM Tris-HCl, pH 8.0; 1 mM MgCl2; 1 mM EDTA; 1% (vol/vol) NP-40; 10% (vol/vol) glycerol; 150 mM NaCl) supplemented with Complete protease inhibitors (Roche) on ice for 20 min. Then cell lysates were sonicated with five 10-s pulses with a sonicator. The sonicated cell lysates were centrifuged at 13,000 rpm for 10 min at 4 °C. Protein concentration was measured using Bradford dye, with different concentrations of BSA as standards. Clear supernatant was mixed with 4x SDS-PAGE loading dye, boiled at 95 °C for 5 min, and cooled on ice. Approximately 30 µg total protein were resolved on a 4-20% gradient SDS-PAGE gel. Then protein samples and pre-stained protein ladders were transferred to PVDF membranes using Tris glycine transfer buffer (Tris base 24 mM, Glycine 194 mM, 10% methanol) with wet transfer at 250 mA for 2 hours in a stirred transfer tank placed in a cold room. The membranes were blocked in 5 % skimmed milk in Tris buffered saline with 0.1% Tween (TBST) for 1 hour at room temperature, then incubated with primary antibodies diluted in 5% milk in TBST overnight at 4°C with the following dilution: anti-GPX4 antibody (1:1000), and anti-beta-Actin antibody (1:1000) were diluted in 5% skimmed milk in TBST, and Anti-HFE (sc-514405) antibody was diluted 1:200 in 5% skimmed milk in TBST. After four 10-min washes with TBST, membranes were incubated with horseradish peroxidase (HRP) conjugated secondary antibody (diluted at a dilution of 1:5000 in 5 % skimmed milk in TBST) for 30 minutes at room temperature. After 4x 10 min wash with TBST, ECL substrate (Pierce) was added, and western blot images were acquired using an i-Bright FL1500 (Invitrogen).

### Telomeric repeat amplification protocol (TRAP) assay

A TRAP assay modified based on previous methods^26^ was used to measure the telomerase activities. LPCs and rLPCs were dissociated with Accutase and counted with a TC20 cell counter (BioRad). Approximately 0.2 million cells were resuspended in 160 µL NP40 buffer with Complete protease inhibitors (Roche) in the procedure described above. Then 2 µL clear cell lysates were used in a 50 µL TRAP reaction including: 5 µL 10x TRAP buffer, 1 µL 50x TRAP primer mix, 1 µL TS primer (AATCCGTCGAGCAGAGTT, 100 ng/µL), 0.4 µL 50 mg/mL BSA, 25 µL 2x Q5, 15.6 µL molecular biology water. The reactions were incubated at 25 °C for 40 min followed by 95 °C 5 min; 28 cycles of (95 °C 30 sec, 52 °C for 30 sec, 72 °C for 45 sec); and 72 °C for 5 min. The TRAP samples were then resolved on a 10% PAGE-TBE gel run at 120v for 90 min. Then the gel was stained with ethidium bromide and imaged with a BioRad gel documentation system.

10x TRAP buffer: 200 mM Tris-HCl, pH 8.3, 15 mM MgCl2, 630 mM KCl, 0.5% Tween20, 10 mM EGTA. 50X Primer mix (100 µL): 10 µL NT primer (ATCGCTTCTCGGCCTTTT, stock 1 µg/µL, final concentration 100 ng/µL), 11.1 µL ACX (GCGCGGCTTACCCTTACCCTTACCCTAACC, stock 100uM, final concentration 100 ng/ul), 1 µL TSNT (AATCCGTCGAGCAGAGTTAAAAGGCCGAGAAGCGAT, serial diluted by 1:100, 1:1000, and 1:1000, stock 100uM, final concentration 1.0 x 10-18 mol/µl), 77.9 µL molecular biology water.

### Lipid treatment of rLPC-hepatocytes

rLPCs were cultured in LPC expansion medium for 1 day for attachment and outgrowth. To induce hepatocyte differentiation in rLPCs, the medium was switched into hepatocyte differentiation medium. Following differentiation, rLPC-hepatocytes were treated with 100 µM palmitate or 100 µM oleate. Fluorescence images were acquired during the process of fatty acid treatment. The fatty acid-containing medium was then removed, and the cells were washed and cultured in hepatocyte differentiation medium. Fluorescence images were acquired during the fatty acid washout process.

### Prussian blue staining

Cells were washed once with PBS, then fixed in 4% PFA for 15 min at room temperature, and washed with PBS for three times. Then cells were incubated with Prussian Blue solution (see below) for 20-30 min at room temperature. After washing three times with distilled water, bright field images were acquired with a Nikon DS-Fi1 color camera attached to a Nikon Ti inverted microscope.

Equal parts of 2% potassium ferrocyanide and 2% (volume/volume) HCl were mixed to make Prussian Blue solution just before use. 6.45 mL 1N HCl was added to 3.55 mL molecular biology water to make 2% (volume/volume) HCl, and 1 mL 20% potassium ferrocyanide was diluted to 9 mL molecular biology water to make 2% potassium ferrocyanide solution.

### Measurement of human albumin in mouse blood samples using ELISA

Mouse blood samples were collected into heparin-coated blood collection tubes (Sarstedt Microvette; CB 300 LH) using submandibular bleeding with lancets^62^. Blood samples were centrifuged at 3000 rcf for 3 min at room temperature, and plasma samples were collected and preserved in a −80 °C freezer. Ultrasensitive Human Albumin ELISA kits (Bethyl Laboratories E88-129) were used to quantify human albumin levels based on the manufacturer’s protocol.

### FerroOrange staining protocol

Dilute FerroOrange 1:1000 in HBSS to make 1 µM solution just before staining. Remove the original medium, and wash cells three times with HBSS. Remove the HBSS buffer, add staining solut and place cells in the incubator for 30 min. Images were acquired with a Nikon Ti microscope with Te Red filter set.

### BODIPY 581/591 C11 staining protocol

Dilute 1 mM BODIPY 581/591 C11 (Life technology, D3861) stock 1:1000 in William’s E medium, and incubate cells in this medium in a 37 °C incubator for 30 min. Wash three times with HBSS, then fluorescence microscopy images were acquired using a Nikon Ti microscope with FITC and Texas Red filter sets.

### Liproxstatin-1 treatment and CellTiter-Glo

*HFE^−/−^* rLPCs were differentiated to hepatocytes in 2D based on the procedures described before. LiproxStatin was added to the differentiation medium with a final concentration of 100 nM. CellTiter-Glo (Promega G7570) was diluted 1:1 with PBS. Then medium from platers was removed, and the diluted CellTiter-Glo reagents were added. After incubation in 37 °C for 10 min, a BioTek Synergy plate reader was used to collect luminescence results.

### mRNA reverse transcription and RT-PCR

Total RNA samples were purified with Qiagen miRNeasy kit based on manufacturer’s instructions. Reverse transcription (RT) was performed using Invitrogen Maxima H minus RT kit based on manufacturer’s instructions. Total RNA (100 ng) was reverse transcribed in a 10 µL reaction, and diluted with 40-90 µL water before Sybr Green based qPCR reaction using Invitrogen powerup 2x qPCR master mix. qPCR reactions were run on a StepOne real-time PCR system followed by ΔΔCt analysis using ACTB as the reference gene.

qPCR primers used in this study:

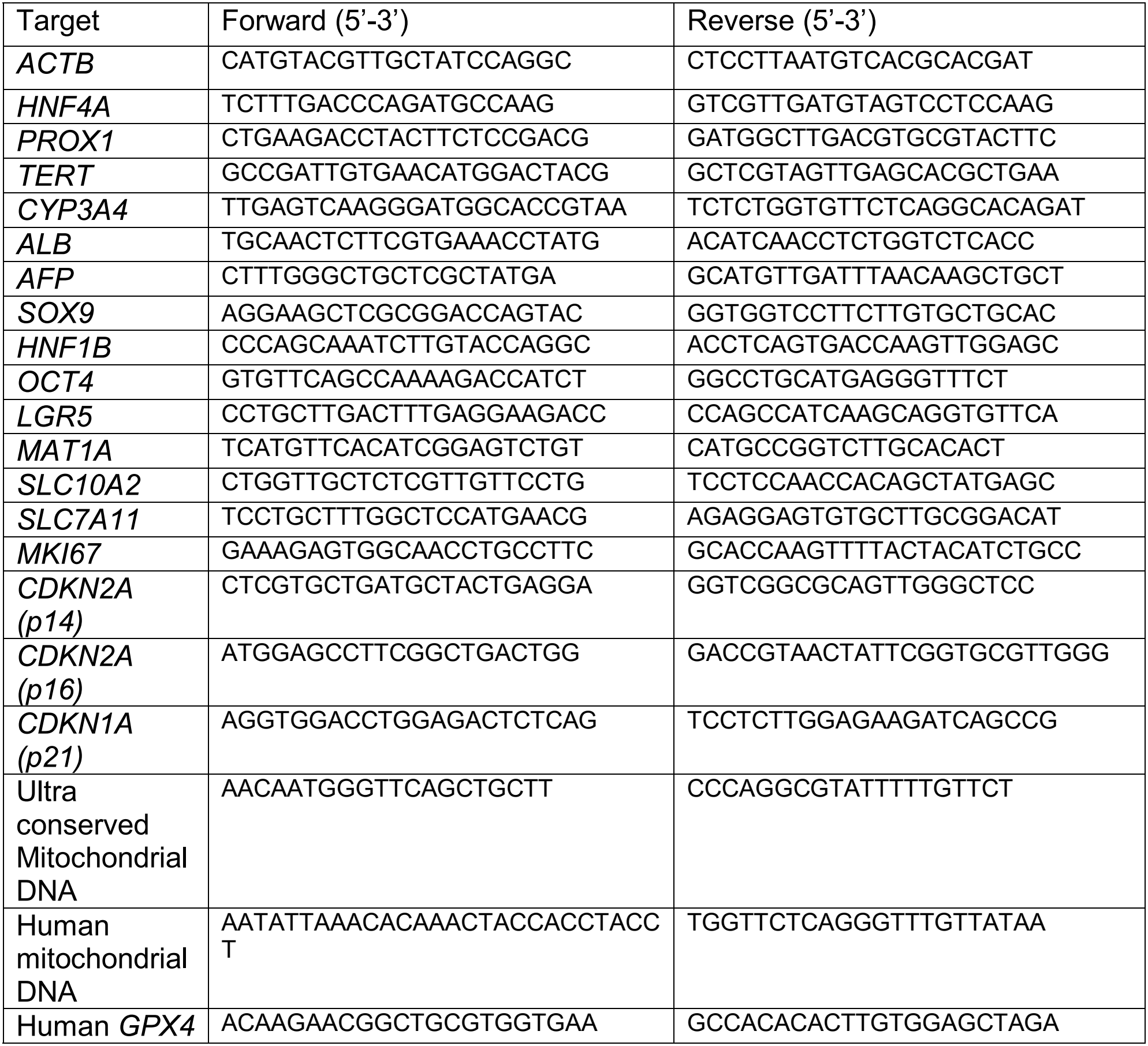

### RNA-seq

Cells for comparative hepatocytes-versus-cholangiocyte analysis, and *HFE^−/−^* experiments were sent to Plasmidsaurus by following their protocol of lysing cells in DNA/RNA shield solution (Zymo) followed by shipping to Plasmidsaurus.

RNA samples for rLPCs, 2D and 3D differentiation were purified with Qiagen miRNeasy kit. Construction of the RNAseq libraries and sequencing on the Illumina NovaSeq X Plus were performed at the Roy J. Carver Biotechnology Center at the University of Illinois at Urbana-Champaign. Purified DNAsed total RNAs were run on a Fragment Analyzer (Agilent) to evaluate RNA integrity. The total RNAs were converted into individually barcoded polyadenylated mRNAseq libraries with the Watchmaker mRNA library prep kit or the SMART-Seq mRNA LP library preparation kit (Takara Bio) following the manufacturers’ protocols. Libraries were barcoded with Unique Dual Indexes (UDI’s) which have been developed to prevent index switching. The final libraries were quantitated with Qubit (ThermoFisher) and the average cDNA fragment sizes were determined on a Fragment Analyzer. The libraries were diluted to 10 nM and further quantitated by qPCR on a CFX Connect Real-Time qPCR system (Biorad) for accurate pooling of barcoded libraries and maximization of number of clusters in the flowcell.

The pooled barcoded RNAseq libraries were loaded on a 10B lane on a NovaSeq X Plus for cluster formation and sequencing. The libraries were sequenced as single-reads 100nt in length. The fastq read files were generated and demultiplexed with the bclconvert 4.1.7 Conversion Software (Illumina, San Diego, CA). The quality of the demultiplexed fastq files was evaluated with the FastQC software, which generates reports with the quality scores, base composition, k-mer, GC and N contents, sequence duplication levels and overrepresented sequences.

### RNA-seq analysis

RNA samples submitted to Plasmidsaurus were processed using their standard analysis pipeline. Briefly, FASTQ file quality was assessed using FastQC v0.12.1. Reads were quality filtered using fastp v0.24.0 with poly-X tail trimming, 3′ quality-based tail trimming, a minimum Phred quality score of 15, and a minimum read length of 50 bp. Quality-filtered reads were aligned to the reference genome using STAR v2.7.11 with removal of non-canonical splice junctions and output of unmapped reads, followed by coordinate sorting using SAMtools v1.22.1. PCR and optical duplicates were removed by UMI-based deduplication using UMIcollapse v1.1.0. Alignment quality, strand specificity, and read distribution across genomic features were assessed using RSeQC v5.0.4 and Qualimap v2.3, and quality-control metrics were aggregated using MultiQC v1.32.

Gene-level expression was quantified using featureCounts (v2.1.1) with strand-specific counting, fractional assignment of multi-mapping reads, exons and 3′ UTRs as features, and grouping by gene_id. Gene counts were annotated with gene biotype and other metadata obtained from the reference GTF file.

For RNA-seq performed at the UIUC Roy J. Carver Biotechnology Center, FASTQ files were aligned to the human reference genome (GRCh38) using STAR (Dobin et al., 2013), and gene-level read counts were generated using featureCounts (Liao et al., 2014).

For differential gene expression analyses, gene-level raw count matrices were analyzed using DESeq2. Genes with an adjusted P value (FDR) < 0.05 and an absolute log2 fold change ≥ 1 were considered differentially expressed. Principal component analysis was performed using variance-stabilized expression values generated using the variance-stabilizing transformation (VST) in DESeq2. Gene set enrichment analysis (GSEA) was performed using the fgsea R package with gene sets obtained from the Molecular Signatures Database (MSigDB) using msigdbr; genes were ranked by the DESeq2 Wald statistic.

### Immunofluorescence and antibodies

H1-hepatoblasts were plated in Matrigel-coated coverslips, differentiated into hepatocytes, then fixed in 4% PFA for 15 min at room temperature. Then cells were permeabilized with 0.1% Triton X-100, followed by blocking in blocking buffer (1% BSA with 0.1% Tween-20) for 20-30 min, and overnight incubation in primary antibodies diluted in the blocking buffer. After four washes with PBST, 1:400 Alexa Fluor-conjugated secondary antibodies were diluted in blocking buffer and were incubated for 30-40 min, followed by washing. Nuclei were stained with 1 µg/mL Hoechst 33258 or 40 nM Sytox green in PBS. After washing with PBS, samples were imaged on a Nikon Ti inverted microscope or a Zeiss LSM900 confocal microscope with a 20x objective.

### QUANTIFICATION AND STATISTICAL ANALYSIS

#### GFP image quantification methods

Fluorescence images of the *GFP^miR-122^* reporter cells were acquired using a Nikon Ti fluorescence microscope. Mono channel images from the GFP channel were exported as TIFF files while preserving the original bit depth. The images were then processed through a custom automated image-analysis pipeline (https://github.com/stemepi/cellpose_automation).

Briefly, TIFF images were imported as two-dimensional arrays and processed using the pretrained Cellpose Cyto3 model for image denoising and cell segmentation. The resulting segmentation masks assigned a unique identifier to each detected cell and were used to define individual regions of interest (ROIs). For each image, the pipeline exported the identified ROIs as an ImageJ-compatible ZIP file and generated a CSV file containing the mean GFP fluorescence intensity of each ROI. The background fluorescence intensity of each image was determined from the lowest intensity value in the image histogram using ImageJ. The background value was then subtracted from the mean fluorescence intensity of each ROI to obtain the background-corrected mean GFP intensity for each individual cell.

Data are presented as mean ± SEM unless otherwise indicated. The definition of n and the number of independent biological replicates are specified in the corresponding figure legends. Statistical analyses were performed using GraphPad Prism (version 10) or R (version 4.3.1). Comparisons between two groups were performed using two-tailed Student’s *t*-test, and *p* < 0.05 was considered statistically significant.

