## Supplemental Figures and Legends for "Overcoming senescence enables renewable human liver progenitor cells for clonal genome editing and disease modeling"

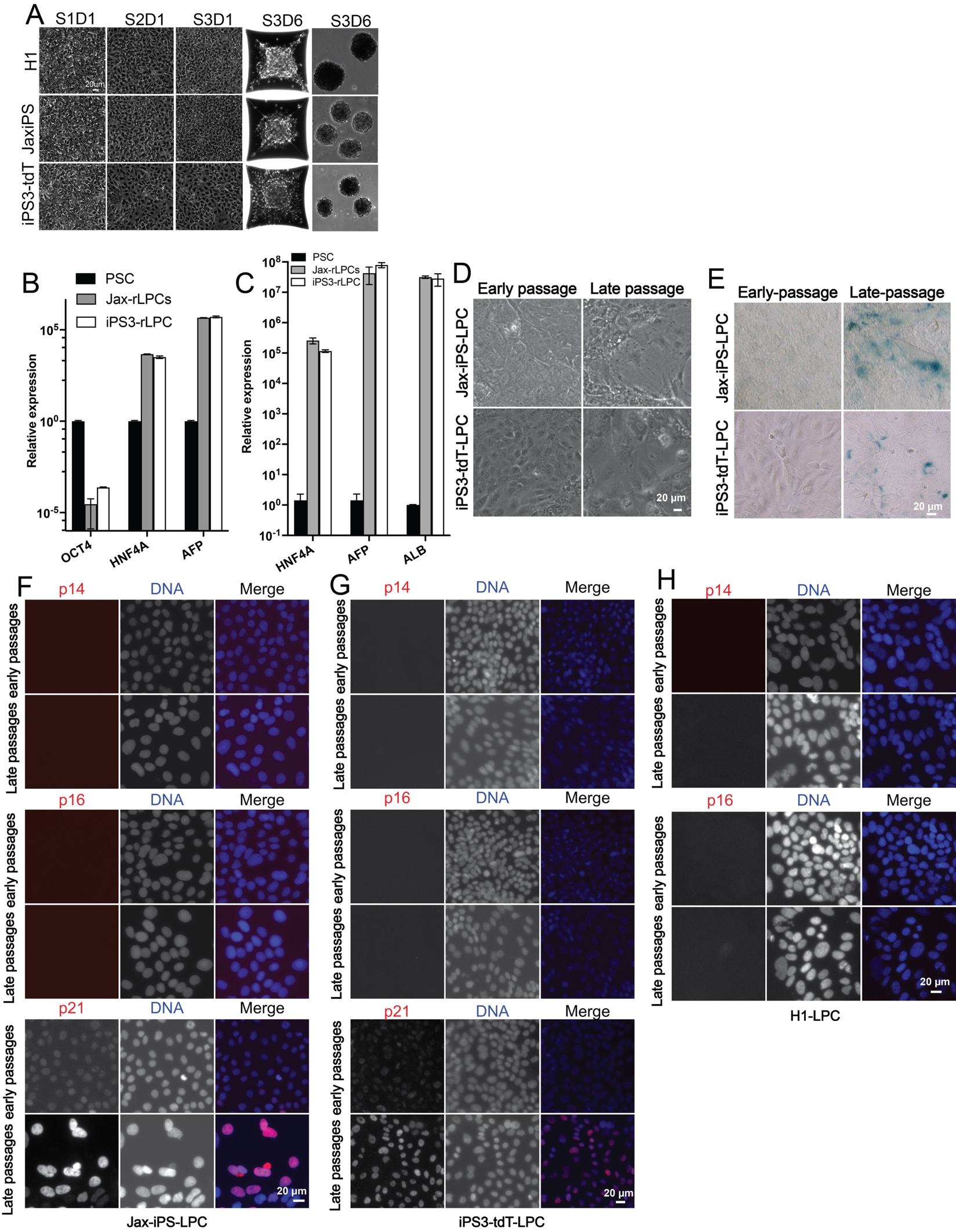

**Supplemental figure 1. LPCs derived from additional hPSCs showed senescence-associated features during expansion.**

(**A**) Representative morphological changes during multi-stage hepatocyte differentiation from H1, Jax iPS and iPS3-tdT hPSCs. (**B**) Gene expression analysis of hepatoblast marker gene expression at Stage 3 in Jax-iPS- and iPS3-derived cells using qPCR. (**C**) Gene expression analysis of hepatocyte-associated marker gene expression at Stage 4 in Jax-iPS- and iPS3-derived cells using qPCR. (**D**) Representative phase-contrast images of early- and late-passage LPCs derived from Jax-iPS and iPS3-tdT cells, showing the emergence of enlarged and flattened cells during passaging. (**E**) Representative SA-β-gal staining of passaged Jax-iPS and iPS3-tdT LPCs. (**F-G**) Representative immunofluorescence staining for p14^ARF^, p16^INK4A^, and p21 in early- and late-passage LPCs derived from Jax-iPS (**F**), iPS3-tdT (**G**). (**H**) Representative immunofluorescence staining for p14^ARF^ and p16^INK4A^ in early- and late-passage LPCs derived from H1 PSCs. *: *p*<0.05, **: *p*<0.01, ****: *p*<0.0001, unpaired two-tailed *t*-tests. Scale bars in A, D, E, F, G, and H: 20 μm.
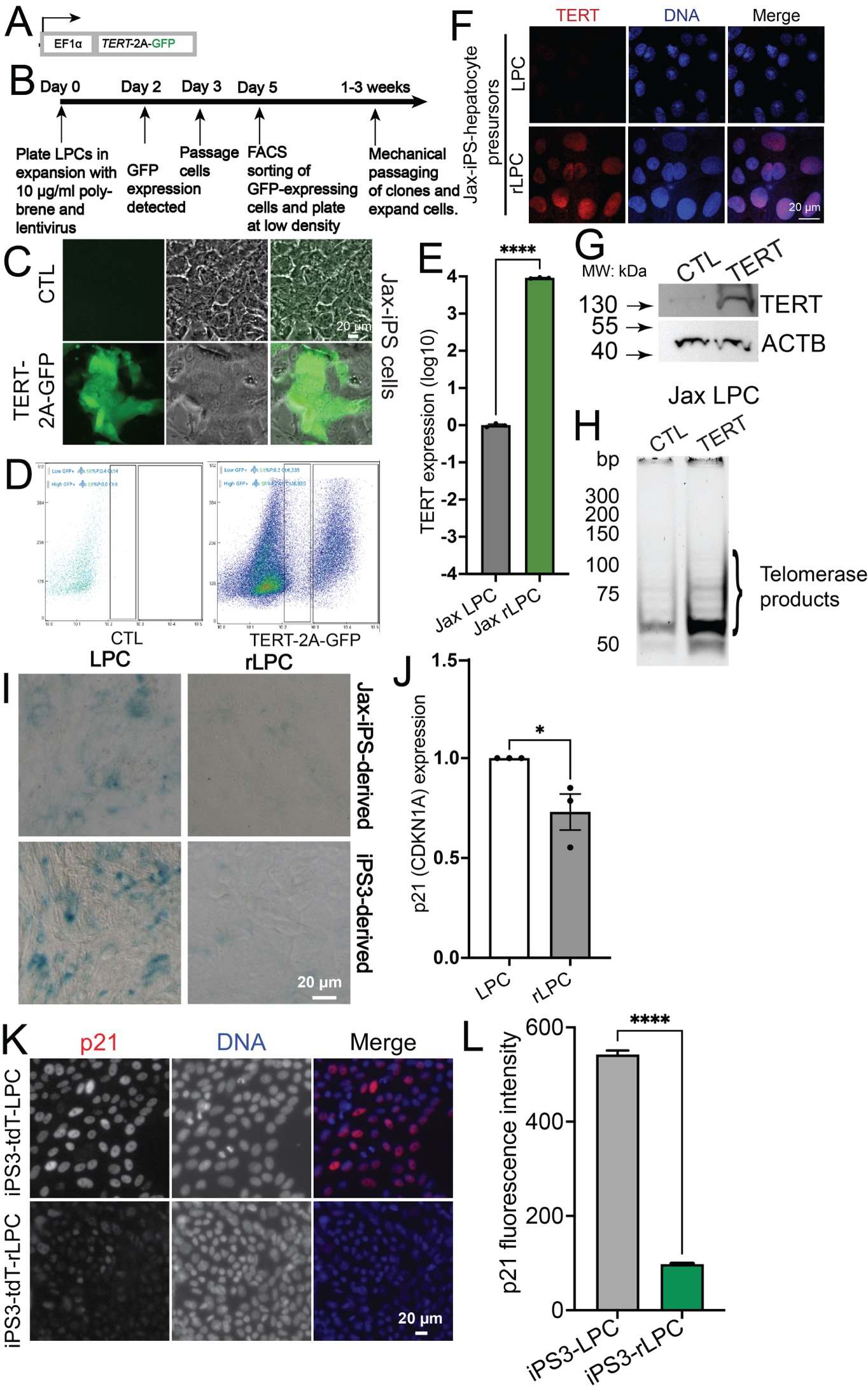

**Supplemental figure 2. TERT expression in LPC attenuates senescence-associated features in LPCs derived from additional hPSC cells.**

(**A**) Design of TERT-2A-GFP expression construct. (**B**) Schematic of experimental strategy to generate TERT-expressing rLPCs. (**C**) Representative fluorescence and phase contrast micrographs of control Jax-iPS-LPCs and LPCs following transduction with the TERT-2A-GFP construct. (**D**) Representative flow-cytometry plots showing isolation of GFP-positive TERT-2A-GFP-expressing LPCs. (**E**) qPCR analysis of *TERT* expression in Jax-LPCs and TERT-expressing Jax-rLPCs. (**F**) Representative immunofluorescence micrographs of TERT expression in Jax-iPS-LPCs and Jax-iPS-rLPCs. (**G**) Western blot of TERT expression in Jax-iPS-LPCs and Jax-iPS-rLPCs. ACTB was used as a loading control. (**H**) TRAP assay showed increased TERT activity in Jax-iPS-rLPCs compared to Jax-iPS-LPCs. (**I**) Representative SA-β-gal staining of LPCs and TERT-expressing rLPCs. (**J**) qPCR analysis of *CDKN1A* expression in iPS3-LPCs and iPS3-rLPCs. (**K**) Representative immunofluorescence staining for p21 in iPS3-tdT LPCs and rLPCs. (**L**) Quantification of p21 immunofluorescence intensity in iPS3-tdT LPCs and rLPCs. *: *p*<0.05, ****: *p*<0.0001, unpaired two-tailed *t*-tests. Scale bars in C, F, I, and K: 20 μm.
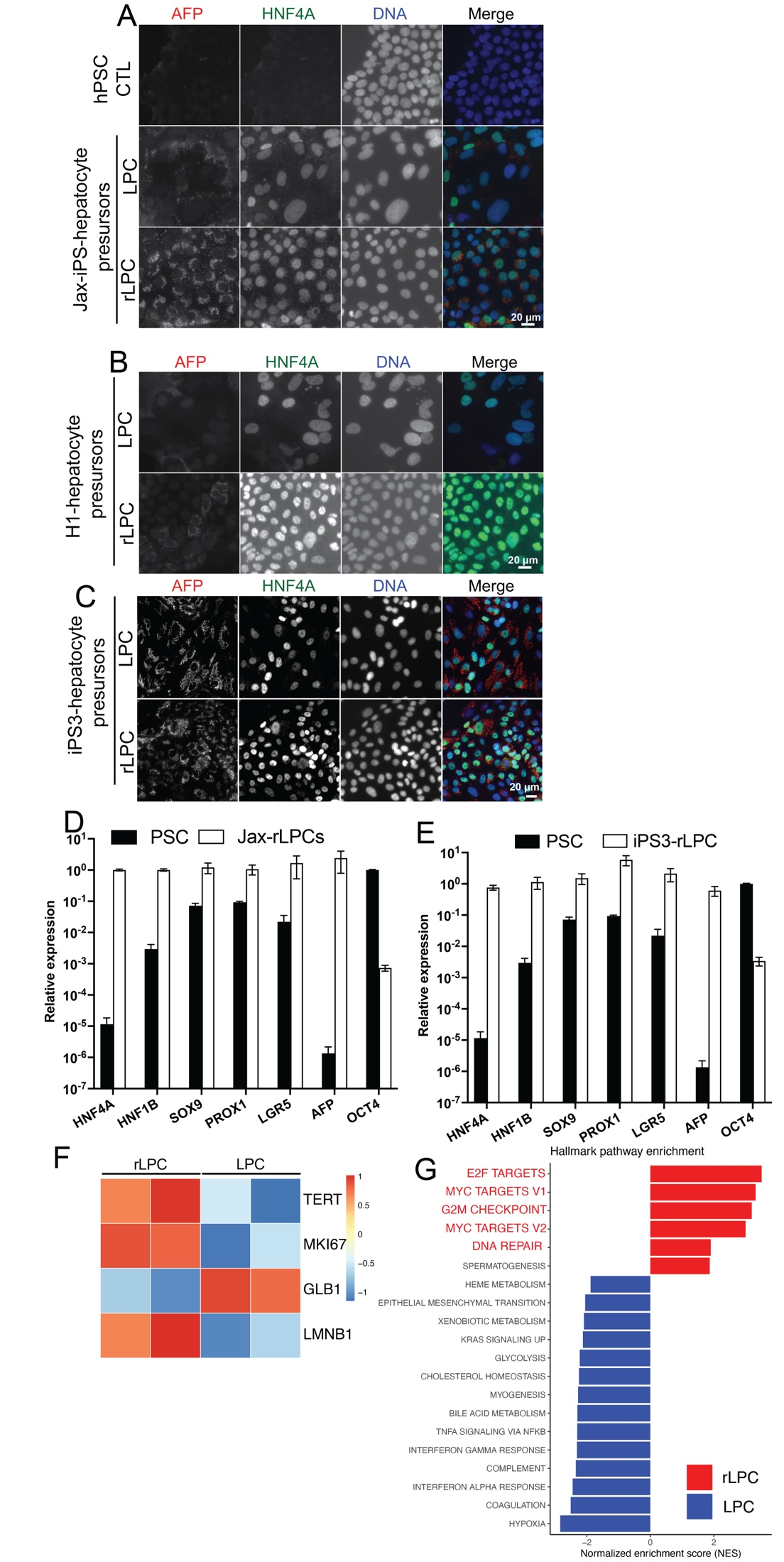

**Supplemental figure 3. Characterization of rLPCs derived from H1, Jax-iPS and iPS3-tdT-hPSCs.**
**(A)** Immunofluorescence analysis of AFP and HNF4A in JAX-iPSC-derived liver progenitor cells (LPCs) and renewable liver progenitor cells (rLPCs). Undifferentiated hPSCs were included as a control (CTL). Nuclei were stained with DNA dye. Scale bar, 20 μm. **(B)** Immunofluorescence analysis of AFP and HNF4A in H1-derived LPCs and rLPCs. Nuclei were stained with DNA dye. Scale bar, 20 μm. **(C)** Immunofluorescence of HNF4A and AFP in iPS3-tdT LPC (top panels) and rLPCs (bottom panels). **(D)** qPCR analysis of liver progenitor-associated genes in undifferentiated hPSCs and iPS3-rLPC. **(E)** qPCR analysis of liver progenitor-associated genes in undifferentiated hPSCs and Jax-rLPCs. Data are presented as mean ± SEM (n=3). **(F)** Heatmap showing expression of *TERT* and senescence-associated genes in iPS3-rLPC samples with relatively high or low TERT expression. **(G)** Hallmark gene set enrichment analysis comparing iPS3-rLPCs with high versus low TERT expression. Positive and negative normalized enrichment scores indicate pathways enriched in the TERT-high and TERT-low groups, respectively.

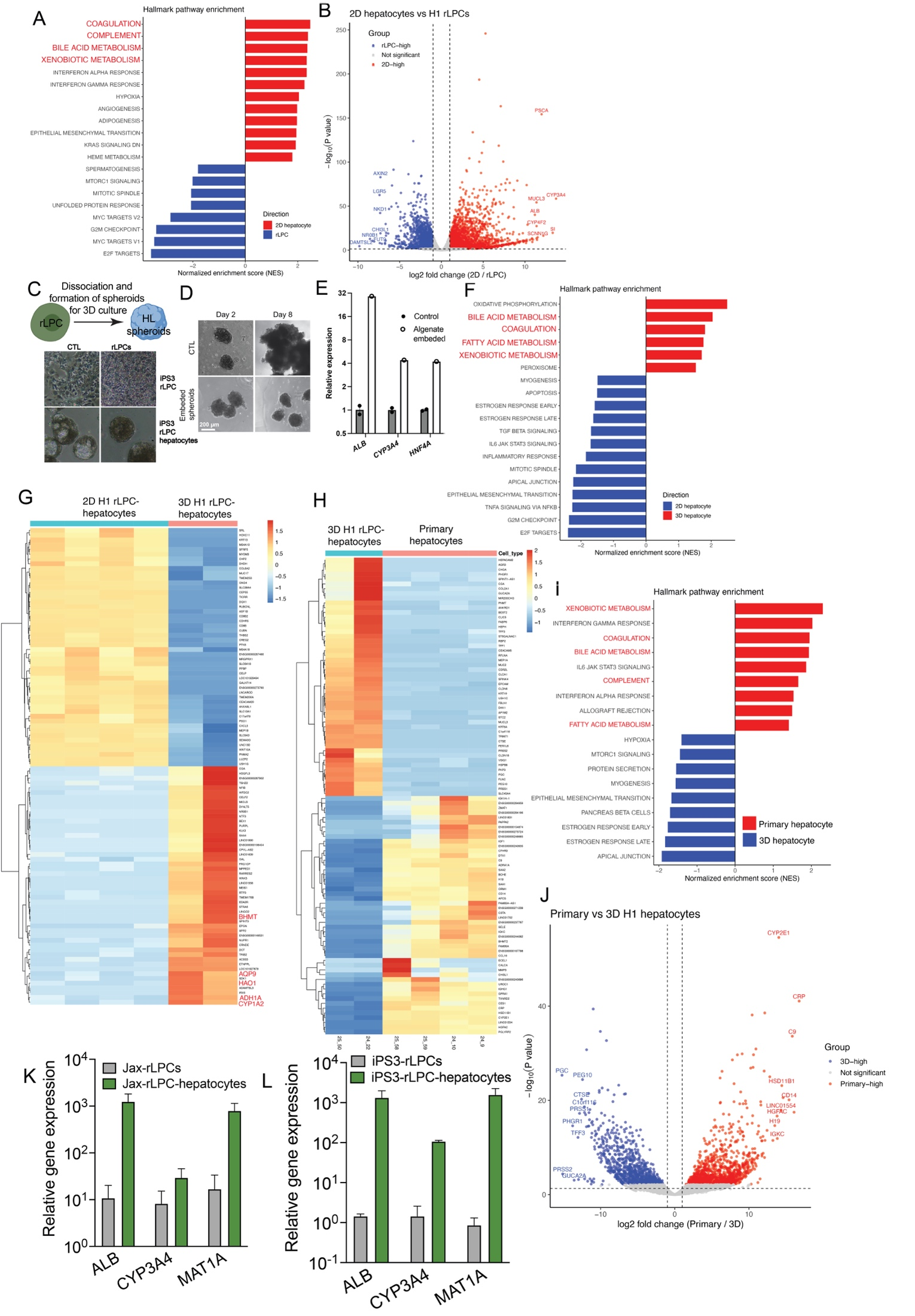
**Supplemental figure 4. Hepatocyte differentiation of additional rLPCs differentiated from H1, Jax iPS, and iPS3-tdT iPS lines.**

(A) Hallmark gene set enrichment analysis (GSEA) comparing 2D rLPC-hepatocytes with undifferentiated rLPCs. Selected significantly enriched pathways are shown. Positive and negative normalized enrichment scores (NES) indicate pathways enriched in 2D rLPC-hepatocytes and rLPCs, respectively. (B) Volcano plot showing differentially expressed genes between 2D rLPC-hepatocytes and rLPCs. Selected hepatocyte-associated genes are labeled. (C) Schematic of the dissociation and formation of spheroids for 3D culture. Representative phase-contrast images show cells before dissociation and during spheroid formation. Scale bar, 200 μm. (D) Differentiation of rLPC-hepatocytes using alginate-embedded 3D culture. Representative phase-contrast images showing spheroid formation at the indicated days of 3D culture. Scale bar, 200 μm. (E) qPCR analysis of hepatocyte-associated genes in control and alginate-embedded cells. (F) Hallmark GSEA comparing 3D and 2D rLPC-hepatocytes. Selected enriched pathways are shown. Positive and negative NES indicate pathways enriched in 3D and 2D rLPC-hepatocytes, respectively. (G) Heatmap showing differentially expressed genes between 3D and 2D H1 rLPC-hepatocytes. (H) Heatmap showing differentially expressed genes between 3D H1 rLPC-hepatocytes and primary human hepatocytes.

(I) Hallmark GSEA and volcano plot comparing 3D H1 rLPC-hepatocytes with primary human hepatocytes. Selected differentially expressed genes are labeled. (J) Volcano plot showing differentially expressed genes between 3D rLPC-hepatocytes and primary hepatocytes. (K) qPCR analysis of hepatocyte-associated genes following hepatocyte differentiation of the Jax rLPCs. (L) qPCR analysis of hepatocyte-associated genes following hepatocyte differentiation of the iPS3 rLPCs.
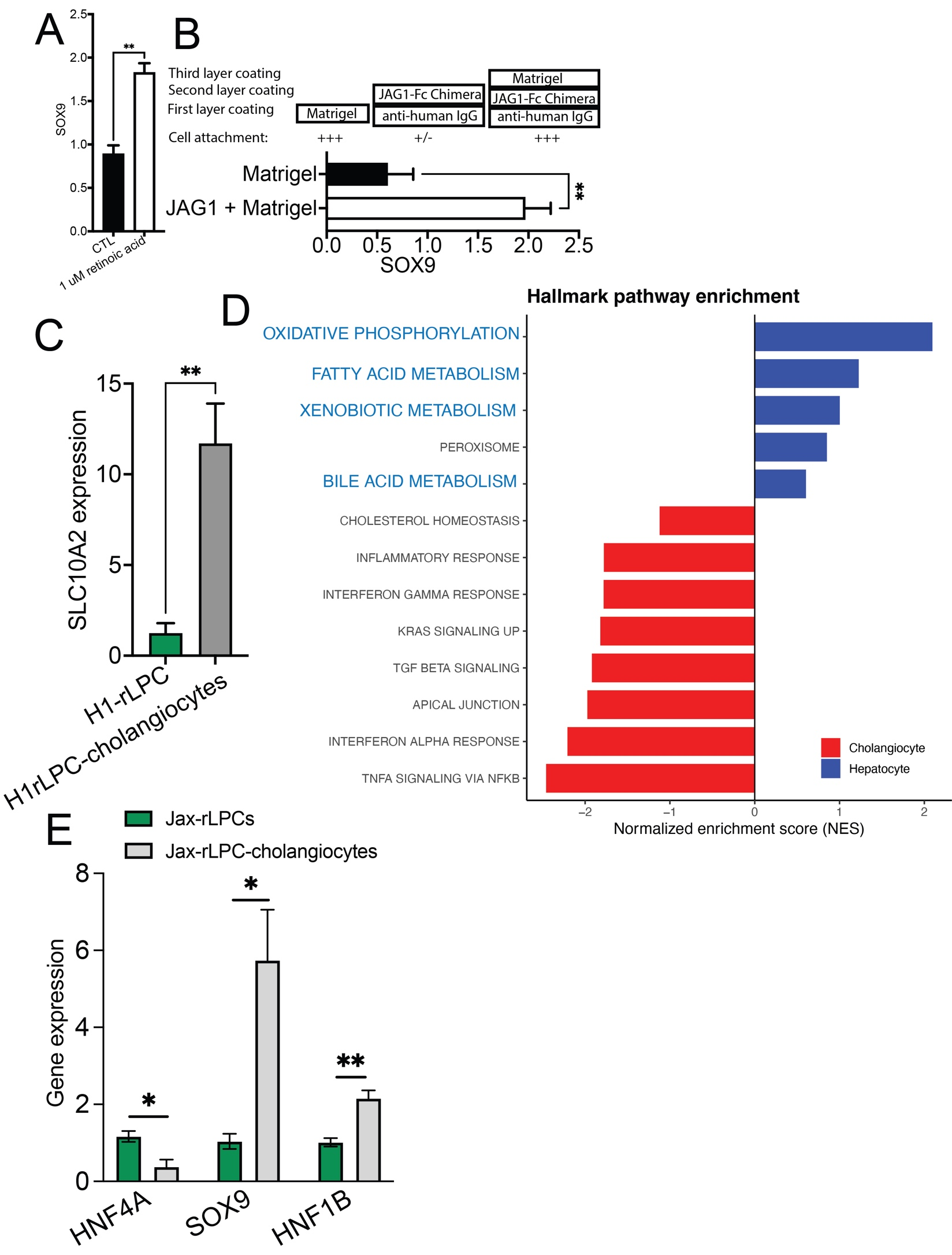

**Supplemental figure 5. Cholangiocyte differentiation of additional rLPC lines.**

(**A**) qPCR measurement of SOX9 expression in H1 rLPC-cholangiocytes treated with control medium or medium supplemented with 1 µM retinoic acid. (**B**) Top panel: a schematic of plate coating with JAG1. Bottom panel: qPCR analysis showed that coating plates with JAG1 increased *SOX9* expression. (**C**) qPCR analysis of *SLC10A2* expression in H1-rLPC-cholangiocytes. (**D**) Hallmark gene set enrichment analysis (GSEA) comparing H1 rLPC-derived cholangiocytes (red) and hepatocytes (blue). Negative normalized enrichment scores (NES; red) indicate pathways enriched in cholangiocytes, whereas positive NES (blue) indicate pathways enriched in hepatocytes. (**E**) qPCR analysis of *HNF4A*, *SOX9*, and *HNF1B* expression in JAX rLPCs and JAX rLPC-derived cholangiocytes. Data are presented as mean ± SEM. *: P < 0.05; **: ***P*** < 0.01; *n* = 3.

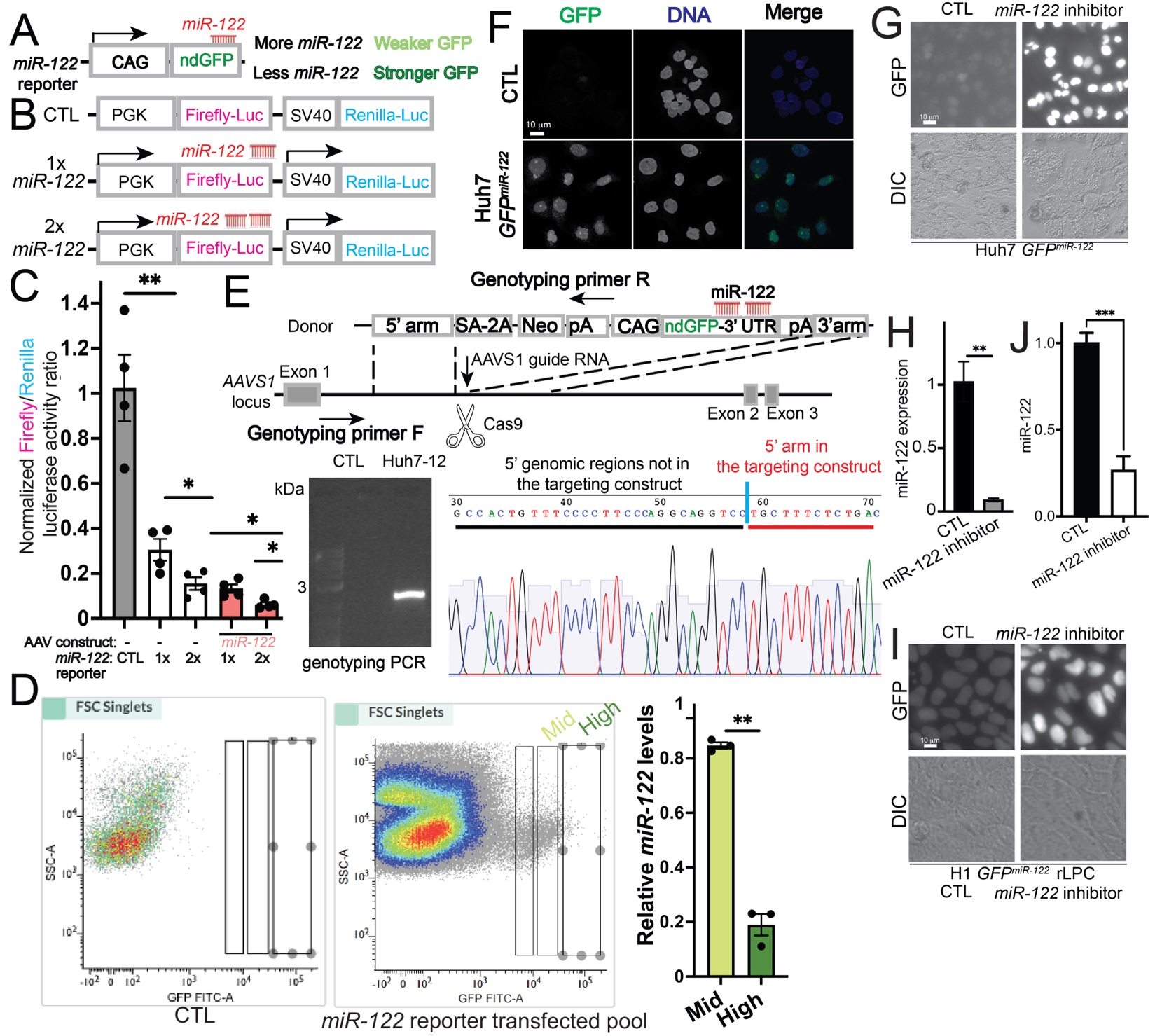

**Supplemental Figure 6. Generation and validation of a *miR-122* reporter construct.**

(**A**) A diagram of *miR-122* reporter cells based on a nuclear unstable GFP. (**B**) A cartoon of *miR-122* dual-luciferase reporter construct (bottom two) vs control (CTL, top panel). (**C**) Normalized firefly/renilla luciferase activities ratio from Huh7 cells. (**D**) Measurement of miR-122 expression in Huh7 miR-122 reporter cells with different GFP intensity. (**E**) Genotyping knockin allele in *miR-122* reporter cells. (**F**) Fluorescence micrographs of Huh7 *GFP^miR-122^* reporter cells. (**G**) Representative fluorescence micrographs of nuclear GFP from Huh7 *GFP^miR-122^* reporter cells treated with a control miR inhibitor (CTL), and a miR-122 inhibitor. (**H**) Measurement of miR-122 expression in Huh7 *GFP^miR-122^* reporter cells using qPCR. (**I**) Representative fluorescence micrographs of nuclear GFP from H1 *GFP^miR-122^* reporter rLPC cells treated with a control miR inhibitor (CTL), and a miR-122 inhibitor. (**J**) Measurement of miR-122 expression in H1 *GFP^miR-122^* reporter rLPC reporter cells using qPCR. (*: *p*<0.05, **: *p*<0.01, ***: *p*<0.001, *t*-test, *n*=4 in C and J, *n*=3 in D, and H. Scale bar in F, G, and I: 10 µm.)

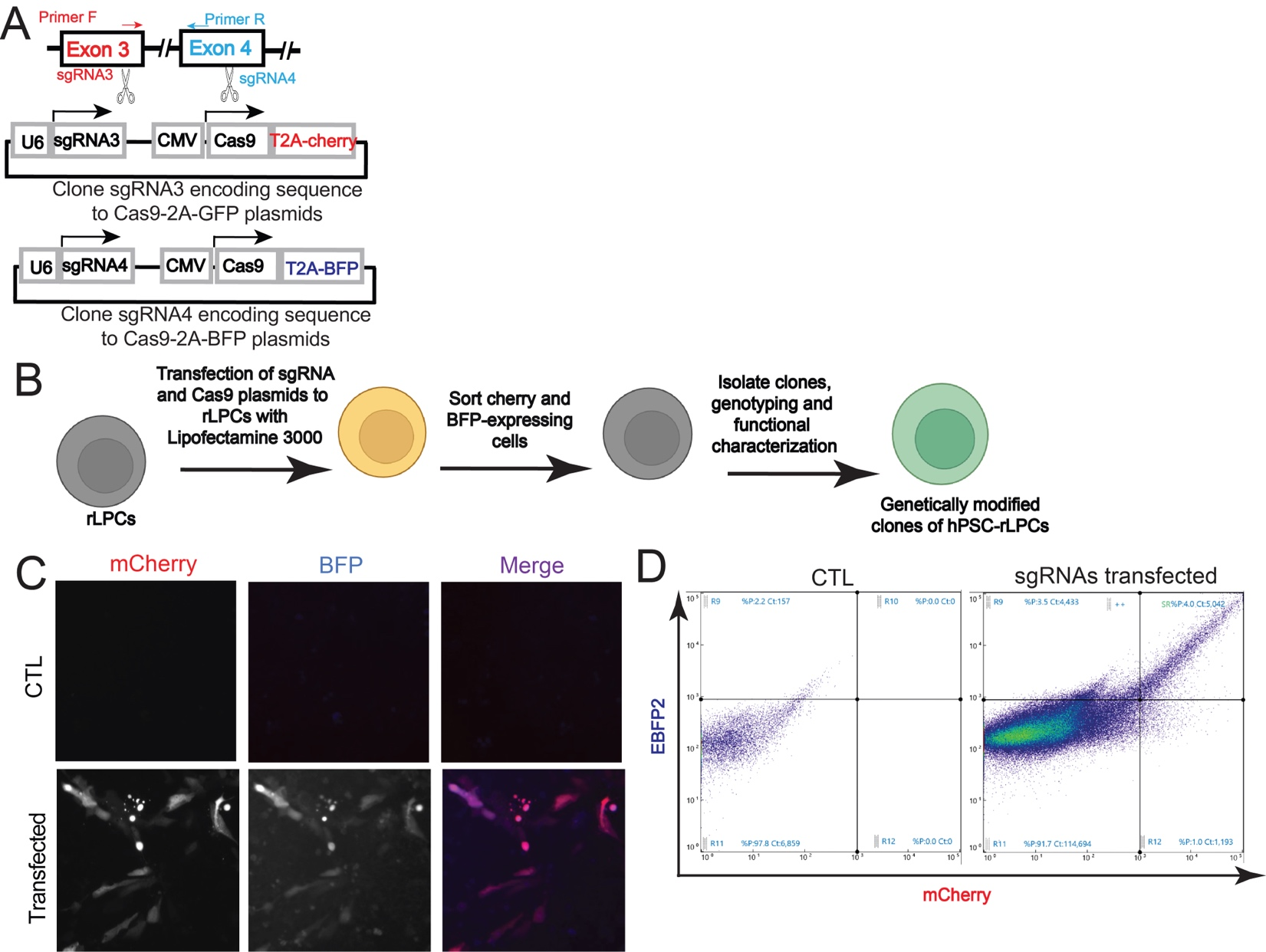

**Supplemental figure 7. Transfection of rLPCs.** (**A**) Design of Cas9-mediated deletion of human *HFE* in hPSC-rLPCs. (**B**) A diagram of experimental design. (**C**) Representative expression of BFP and mCherry one day after transfection of two sgRNA plasmids. (**D**) Representative FACS sorting experiments to isolate BFP and mCherry expressing rLPCs.

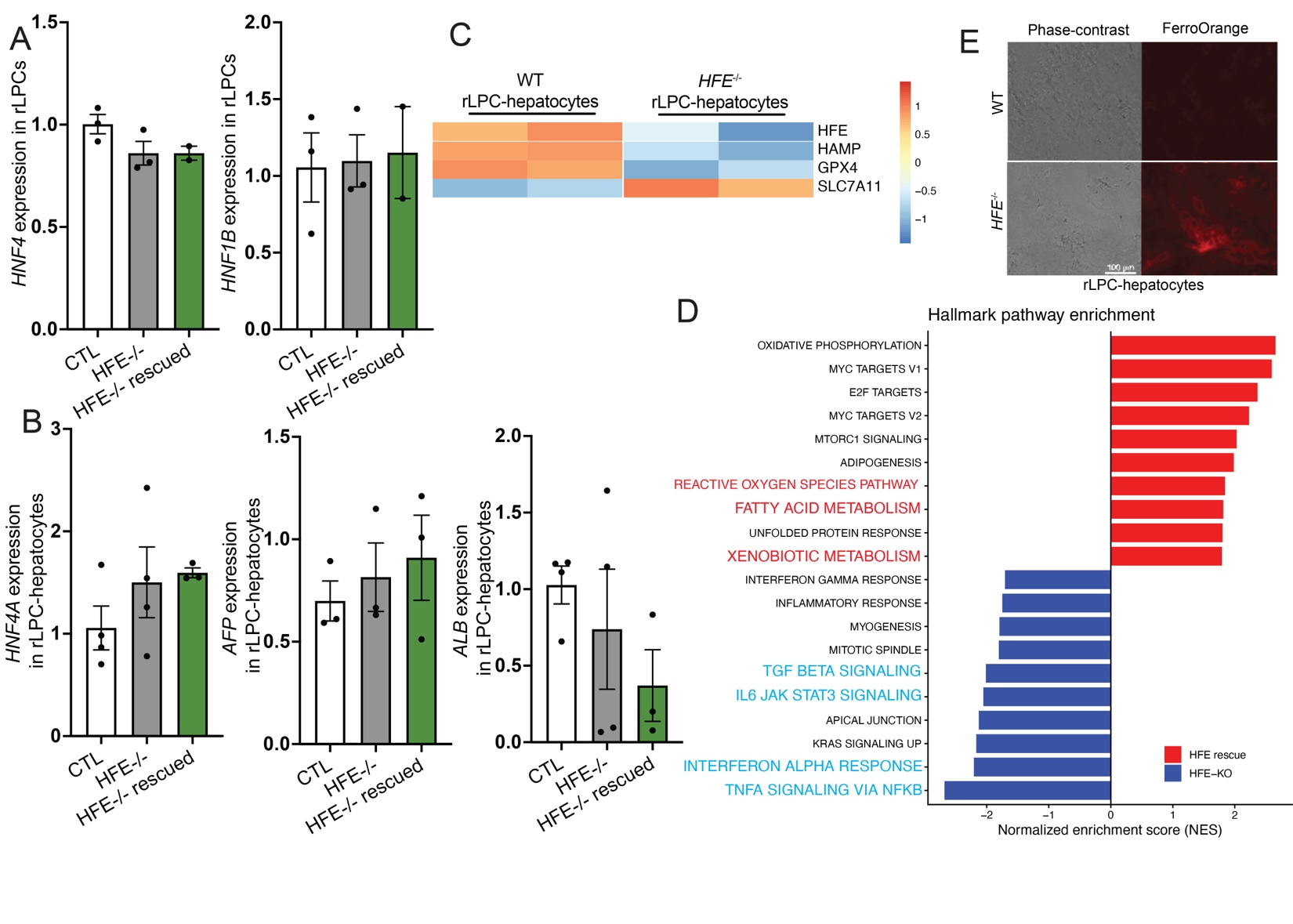

**Supplemental figure 8. Molecular characterization of wild-type, *HFE*^−/−^, and HFE-rescued *HFE*^−/−^ rLPC-hepatocytes.**

(**A**) qPCR analysis of liver precursor markers in control, *HFE*^-/-^, and *HFE*^-/-^ HFE rescued rLPCs. (**B**) qPCR analysis of hepatocyte markers in control, *HFE*^-/-^, and *HFE*^-/-^ HFE rescued rLPC-hepatocytes. (**C**) Heatmap showing RNA-seq expression of genes associated with iron homeostasis and hemochromatosis-relevant genes in wild-type control and *HFE*^−/−^ rLPC-hepatocytes. Expression values are row-scaled across samples. (**D**) Hallmark gene set enrichment analysis (GSEA) comparing *HFE*^−/−^ and *HFE*-rescued rLPC-hepatocytes. Negative normalized enrichment scores (NES; blue) indicate pathways enriched in *HFE*^−/−^ rLPC-hepatocytes, whereas positive NES (red) indicate pathways enriched following *HFE* rescue. (**E)** FerroOrange staining of Fe^2+^ in HFE-/- rLPC-hepatocytes. Scale bar, 100 μm. Data in A and B are presented as mean ± SEM, n=3.
